# SampleDisco: harmonizing single-cell data across studies and modalities to reveal sample heterogeneity

**DOI:** 10.64898/2026.11.27.769813

**Authors:** Hua Jiang, Hongkai Ji

## Abstract

Single-cell studies increasingly profile large numbers of biological samples, creating new opportunities to investigate sample-level heterogeneity, identify disease subtypes, and characterize cellular programs associated with disease progression. These opportunities, however, introduce challenges beyond conventional cell-level analyses. Accurately quantifying sample similarity is essential but remains challenging when sample phenotypes are unknown, samples originate from different studies with batch effects, or samples are profiled using distinct omics modalities. Here, we present SampleDisco, an unsupervised computational framework for harmonizing samples across modalities and studies in a shared embedding space. SampleDisco integrates multi-resolution cellular composition and reference-relative mean displacement of cell-type-specific molecular profiles, enabling cross-modal sample embedding without paired measurements. Across diverse benchmarks, SampleDisco outperforms existing methods in preserving biological variation associated with tissue identity, disease state, developmental stage, and age while mitigating unwanted modality and cohort effects. We demonstrate SampleDisco’s versatility in identifying major sources of sample heterogeneity, discovering sample subtypes, and transferring sample labels across cohorts and modalities.

## 1 Introduction

Single-cell sequencing [1] has transformed biological research by resolving cellular heterogeneity [2–5] and dynamic cell-state transitions in development and disease [6–8]. Computational analyses have largely focused on cells, using methods for clustering, cell-type annotation, trajectory inference, and differential expression and abundance testing to characterize cellular populations [9–15]. Complementary single-cell omics assays profile diverse modalities spanning the genome, transcriptome, epigenome, and proteome, providing distinct views of cell identity and regulation that deepen biological interpretation [16–22]. This diversity has motivated methods that learn shared cell representations, such as embeddings in a common space, across RNA, chromatin accessibility (ATAC), protein, and other modalities. These methods use a range of strategies, including graphs, weighted neighborhoods, mosaic integration, and weakly linked features [23–30]. Together, these advances enable cells to be aligned across increasingly heterogeneous experiments.

As experiments profile increasing numbers of samples, and samples from individual studies are integrated into large-scale cell atlases, single-cell analyses are expanding beyond the cell level to address sample- and population-level questions [31–35]. A central objective at this scale is to compare samples, each comprising thousands of cells, and identify the cellular programs underlying sample heterogeneity (**Fig. 1A**). Such comparisons can stratify patients, map disease progression, and link inter-sample variation to features measured by single-cell assays. As with cell embeddings, a shared sample embedding that harmonizes samples and reflects their biological similarities through pairwise embedding distances provides a critical foundation for these analyses. It can support unsupervised sample clustering, sample-level trajectory inference [36– 39], and other supervised or unsupervised approaches to pattern discovery [40–42].

**Fig. 1.**
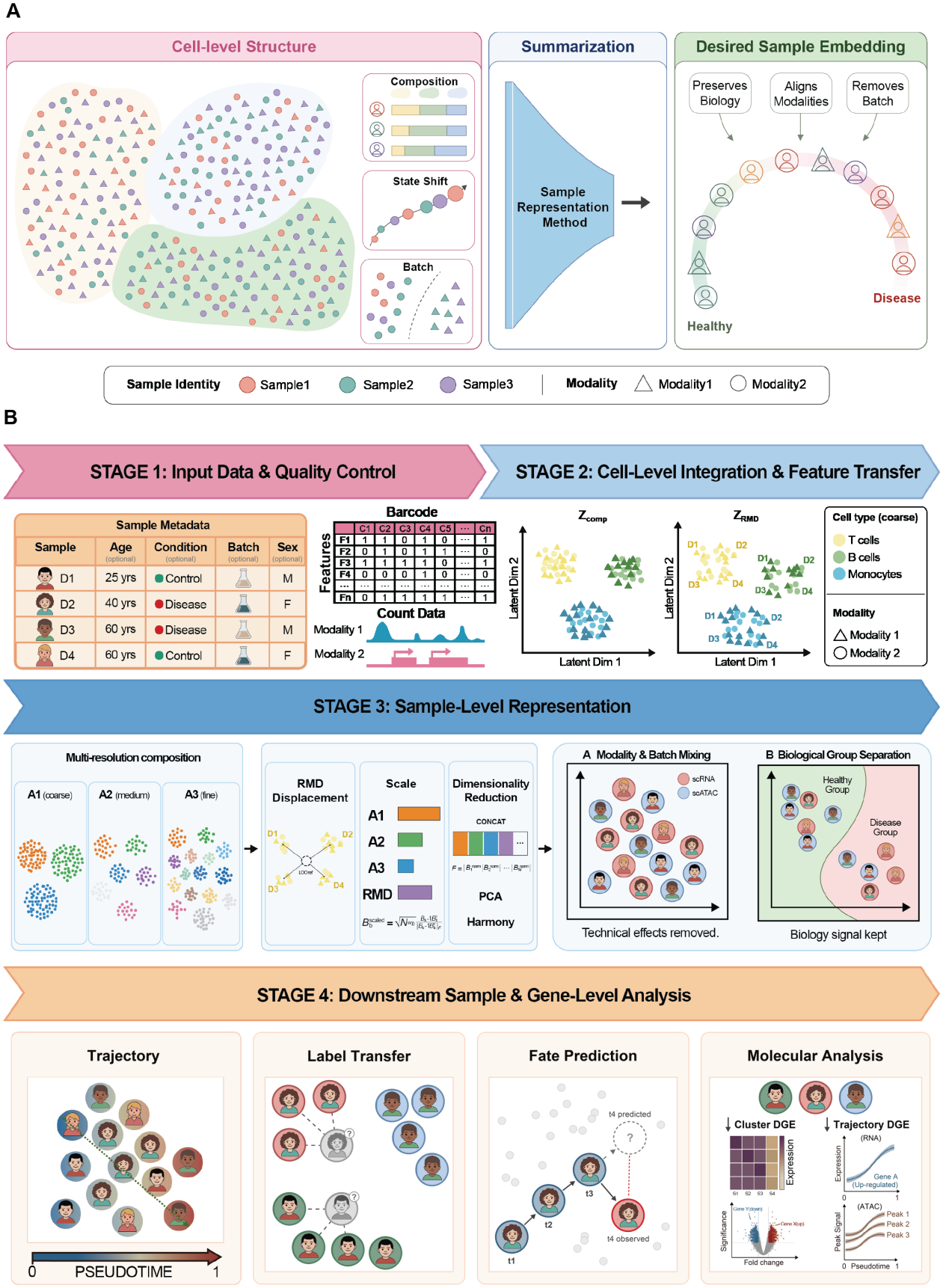
SampleDisco combines cellular composition and molecular displacement in a sample embedding. (**A**) Conceptual schematic of cell-level heterogeneity, sample summarization and the target sample embedding. (**B**) Four-stage workflow. Stage 1 takes count matrices and sample metadata as input. Stage 2 constructs the composition and displacement cell spaces, **Z**_comp_ and **Z**_RMD_. Stage 3 builds coarse, medium and fine composition blocks (**A**_1_, **A**_2_ and **A**_3_) together with a reference-relative mean displacement (RMD) block, then scales and concatenates the blocks, reduces them by principal component analysis (PCA) and applies sample-level Harmony correction. Stage 4 uses the resulting shared sample embedding for trajectory analysis, label transfer, fate prediction and molecular analysis.

Constructing such an embedding is nontrivial. An effective sample embedding must preserve biologically meaningful variation across samples in both cellular composition and cell-type-specific molecular profiles while minimizing unwanted technical variation. This challenge is particularly pronounced in unpaired multi-omics data, where samples are profiled using different omics modalities (e.g., RNA and ATAC), often across independent cohorts, without known sample-level correspondence. To enable cross-modal sample integration and comparison, sample embeddings must preserve biological structure associated with tissue identity, disease state, developmental stage, and donor heterogeneity both within and across modalities, while mitigating unwanted study, batch, and modality effects.

Existing sample-level analysis methods address various aspects of this challenge, including optimal transport and density-based representations of cell distributions [36, 39, 42, 43], neighborhood-abundance analysis [44], factor and tensor models [40, 45, 46], and generative, contrastive, or attention-based representation learning [38, 41, 47, 48]. However, a recent benchmark found that baseline approaches based on cell-type composition and pseudobulk gene expression performed comparably to or better than more sophisticated methods for unsupervised patient stratification [49]. As our results below further demonstrate, biologically meaningful variation across samples can manifest at different levels of single-cell data, suggesting that no single representation is consistently optimal across datasets and analytical tasks. Moreover, despite the increasing availability of multi-omics datasets, existing sample-level methods are designed primarily for single-omics or paired multi-omics data and do not support sample-level integration and comparisons across unpaired modalities. These limitations highlight the need for a cross-modal sample embedding framework that builds upon advances in cell-level integration, preserves diverse sources of biological variation across samples profiled using different modalities, and mitigates unwanted technical effects.

Here, we introduce SampleDisco, an unsupervised computational framework for cross-modal and cross-study sample embedding and downstream analysis. Building on an integrated cell-level embedding, SampleDisco maps samples profiled across different omics modalities into a shared embedding space without requiring paired measurements. It combines two complementary approaches to characterizing cross-sample variation: multi-resolution cellular composition and reference-relative mean displacement (RMD) of cell-type-specific molecular profiles. We show that these two approaches capture complementary biological information across datasets. In diverse benchmark datasets, SampleDisco outperformed existing methods in preserving tissue, disease, and developmental structure while mitigating unwanted modality and cohort effects. We further demonstrate the versatility of SampleDisco in identifying sample subtypes, uncovering major sources of sample heterogeneity, transferring sample labels across modalities, and tracking longitudinal transitions in health states.

## 2 Results

### 2.1 Multi-resolution cellular composition and molecular displacement capture complementary sample variation

Given a collection of samples profiled using single-cell technologies across one or more omics modalities (e.g., scRNA-seq and scATAC-seq), SampleDisco constructs a low-dimensional sample embedding that preserves biologically meaningful variation across samples while mitigating unwanted variation associated with modality, study cohort, batch, and other confounding factors (**Fig. 1B**).

Biological variation across samples can manifest in two major forms: differences in cellular composition, reflecting the expansion or depletion of particular cell populations, and shifts in cell-type-specific molecular profiles, reflecting changes in the transcriptome, epigenome, or other molecular characteristics of cells of the same type across samples. Accordingly, SampleDisco characterizes each sample through two complementary channels: the composition channel and the displacement channel.

The composition channel summarizes the distribution of cells across cellular populations at three resolutions. Coarse-resolution composition captures changes in the abundance of major cell types, whereas medium- and fine-resolution compositions capture increasingly subtle differences in local occupancy within the cell embedding space. Cell populations are identified through unsupervised clustering of a harmonized cell embedding, termed the composition embedding **z**^comp^. This embedding is constructed to preserve cell-level heterogeneity while removing sample-associated biological and technical variation within cell types, thereby aligning cells of the same type across samples.

The displacement channel uses reference-relative mean displacement (RMD) to quantify sample-specific shifts in the molecular profile of each coarse cell type relative to a leave-one-out reference constructed from comparable samples. These shifts are quantified in a second harmonized cell embedding, termed the displacement embedding **z**^RMD^. Unlike the composition embedding, the displacement embedding preserves both cell-level heterogeneity and sample-associated biological variation while mitigating unwanted technical effects. By harmonizing cells from different modalities in a shared embedding space, SampleDisco quantifies molecular profile shifts across samples irrespective of their original modalities, enabling cross-modal comparisons of within-cell-type molecular variation. To improve estimation stability, RMD is computed only at the coarse cell-type resolution, as displacement estimates at medium and fine resolutions may be sensitive to sampling noise arising from smaller cell counts.

SampleDisco constructs the final sample embedding by normalizing, weighting, and fusing four representation blocks: three composition blocks corresponding to different cellular resolutions and one RMD block. Characterizing the two channels separately before fusion allows SampleDisco to distinguish samples that differ in cellular composition from those that exhibit similar composition but distinct within-cell-type molecular profiles.

Integrating multi-resolution cellular composition and molecular displacement is important for robust characterization of sample similarity because the predominant sources and resolutions of sample heterogeneity vary substantially across datasets. Consequently, no single representation is consistently optimal across datasets.

To illustrate this complementarity, we first applied SampleDisco to the ENCODE multi-tissue scRNA-seq and scATAC-seq dataset, comprising 88 samples from 44 specimens across 10 tissues [50, 51]. Cell-level integration aligned RNA and ATAC cells in a shared latent space, achieving strong cross-modal mixing (**Fig. 2A**; Supplementary Fig. 1). Cellular composition is a characteristic signature of tissue identity [52, 53]. Consistent with this expectation, when RNA and ATAC samples were ordered by tissue, pairwise sample similarity maps derived from the coarse-, medium-, and fine-resolution composition blocks revealed clear tissue-associated structure across modalities, with fine-grained patterns of sample similarity captured at different resolutions (**Fig. 2B(1)–(3)**; **Supplementary Methods 2**). In contrast, the RMD-based similarity map exhibited less sharply delineated tissue structure (**Fig. 2B(4)**). Following block fusion and sample-level correction, the integrated similarity map exhibited stronger within-tissue similarity than any individual block (**Fig. 2C**).

**Fig. 2.**
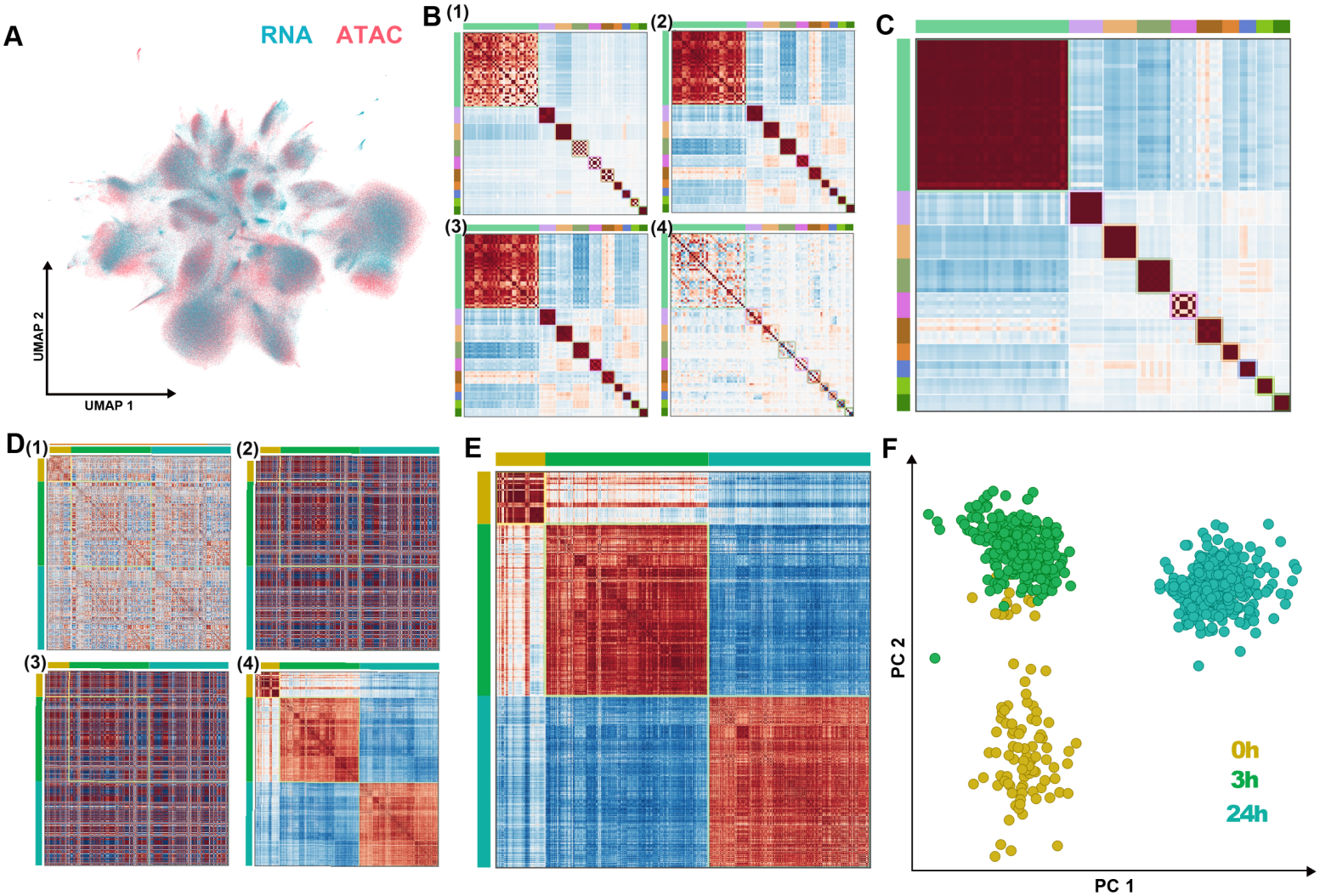
Representation blocks encode different sample relationships before fusion. (**A**) Uniform manifold approximation and projection (UMAP) of the ENCODE multi-tissue cross-omics cell embedding, with cells colored by modality. The composition embedding is shown. The displacement embedding is shown in **Supplementary Fig. 1B**. (**B**) Pairwise similarity matrices for the four representation blocks of the ENCODE cohort, on 88 samples (44 RNA and 44 ATAC) from 44 specimens across 10 tissues: B(1), coarse-resolution composition (**A**_1_); B(2), medium-resolution composition (**A**_2_); B(3), fine-resolution composition (**A**_3_); and B(4), reference-relative mean displacement (RMD). Rows and columns are ordered by tissue. Side bars mark tissue, and the outlined diagonal blocks delimit within-tissue comparisons. (**C**) Pairwise similarity matrix of the fused ENCODE sample embedding, with the same ordering and annotation. (**D**) The same four blocks for 790 scBloodNL samples (104 untreated, 344 at 3 h, and 342 at 24 h), ordered by stimulation timepoint: D(1), **A**_1_; D(2), **A**_2_; D(3), **A**_3_; and D(4), RMD. (**E**) Pairwise similarity matrix of the fused scBloodNL sample embedding. Side bars in (**D**) and (**E**) mark timepoint, keyed in (**F**). (**F**) PC1 and PC2 of the scBloodNL sample embedding, colored by timepoint. Every matrix shows cosine similarities computed after centering each feature across samples: red is positive, white near zero, and blue negative.

We next examined the RNA-only scBloodNL cohort, comprising peripheral blood mononuclear cells (PBMCs) stimulated with *Candida albicans, Mycobacterium tuberculosis*, or *Pseudomonas aeruginosa* and profiled at 3 h and 24 h, together with untreated controls [54]. Unlike the ENCODE dataset, the composition-based similarity maps exhibited relatively weak temporal structure (**Fig. 2D(1)–(3)**), whereas the RMD-based map revealed pronounced organization according to stimulation time (**Fig. 2D(4)**). This pattern suggests that the temporal response to stimulation is reflected more strongly in within-cell-type molecular changes than in changes in cellular composition. The fused similarity map preserved this temporal structure, and the resulting sample embedding clearly separated the untreated baseline, 3 h, and 24 h conditions (**Fig. 2E,F**). Among stimulated samples, association analysis between individual embedding components and sample metadata revealed a substantially higher maximum per-component *R*^2^ for stimulation time (0.95, observed for the first principal component (PC1)) than for stimulus identity (0.26, achieved at PC3), with both associations remaining statistically significant after false discovery rate correction (FDR *<* 0.05). These findings are consistent with the dominant temporal response and more subtle stimulus-specific responses reported in the original study [54].

Together, these examples demonstrate that cellular composition and molecular displacement capture complementary sources of sample-level variation. Integrating both channels enables SampleDisco to accommodate diverse sources of biological heterogeneity and construct robust sample embeddings across datasets.

### 2.2 Paired RNA–ATAC benchmarks demonstrate SampleDisco’s cross-modal embedding performance

To evaluate SampleDisco’s ability to harmonize samples profiled using distinct modalities in a shared embedding space, we used paired RNA–ATAC datasets as benchmarks. These datasets provide measurements of gene expression and chromatin accessibility from the same biological specimens, establishing known sample correspondences for objectively assessing cross-modal alignment accuracy. Following the strategy adopted in cell-level integration benchmarks [23, 28], we withheld pairing information from SampleDisco and used it exclusively for evaluation. We applied SampleDisco with default parameter settings to four paired datasets.

The first dataset was the ENCODE multi-tissue dataset introduced above, in which each of the 44 specimens contributed an RNA sample and an ATAC sample. In the unsupervised SampleDisco embedding, samples grouped by tissue identity, with ovary and pancreas samples distinctly separated from those of other tissues (**Fig. 3B**). RNA and ATAC samples were well mixed, and paired samples originating from the same specimen were positioned close to one another (**Fig. 3A**).

**Fig. 3.**
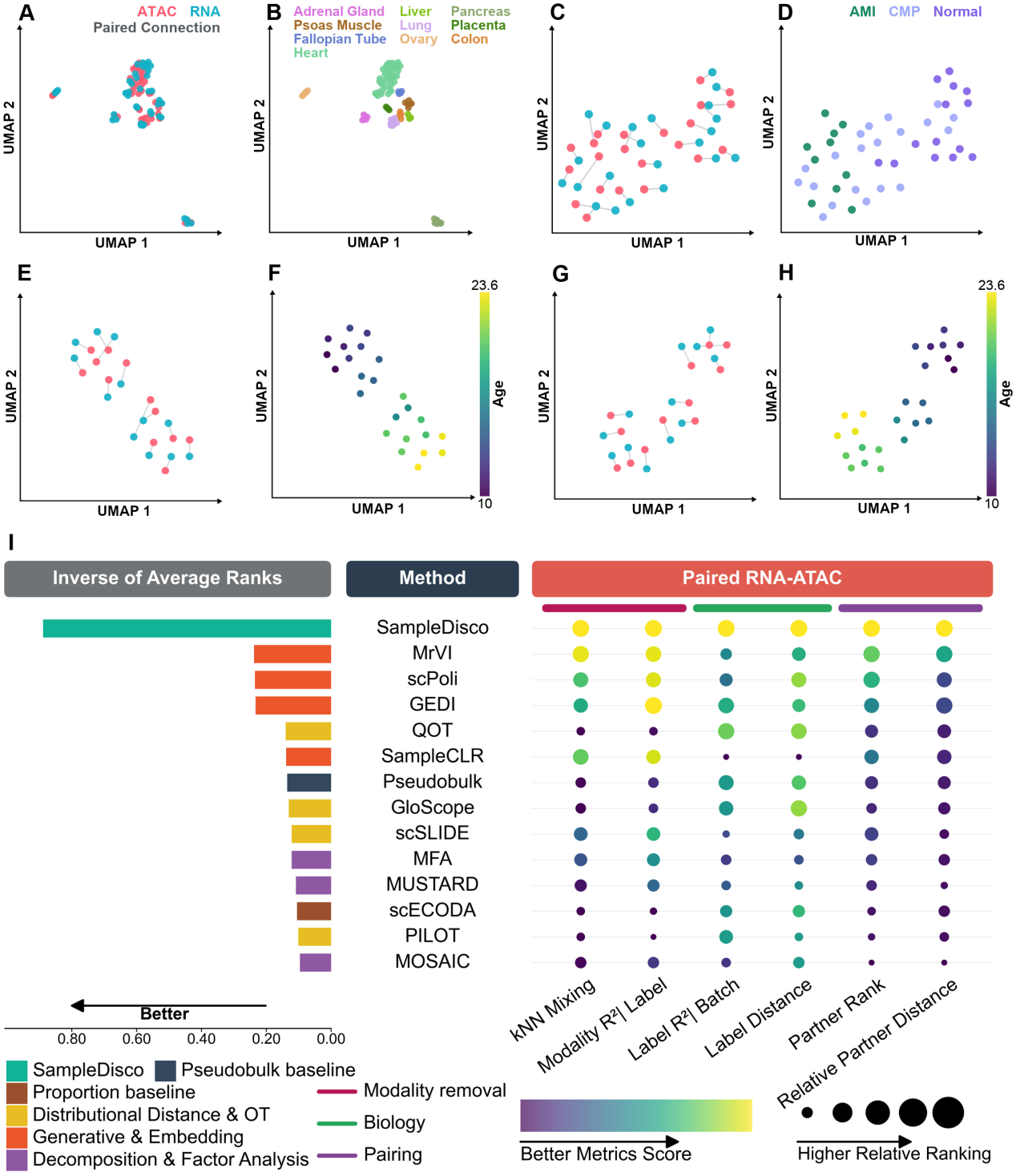
SampleDisco aligns paired modalities while retaining biological sample structure. Panels A–H show UMAPs of the 10-dimensional sample embedding for each paired dataset, colored by modality and by its biological label. (**A, B**) ENCODE, by modality (**A**) and tissue (**B**) (*n* = 88 samples, 44 RNA and 44 ATAC, from 44 specimens). (**C, D**) Heart, by modality (**C**) and disease state (**D**) (*n* = 44 samples, 22 RNA and 22 ATAC, from 22 specimens in three disease states: control, cardiomyopathy (CMP) or acute myocardial infarction (AMI)). (**E, F**) Lutea, by modality (**E**) and developmental age (**F**) (*n* = 24 samples, 12 RNA and 12 ATAC, from 12 fetuses). (**G, H**) Retina, by modality (**G**) and developmental age (**H**) for the same 12 fetuses (*n* = 24 samples, 12 RNA and 12 ATAC). Gray lines join the RNA and ATAC samples of each specimen. In F and H, dark purple denotes younger and yellow older samples from 70 days (10.0 weeks) to 165 days (23.6 weeks) post-conception. (**I**) Benchmark of 14 methods, averaged over the four datasets. Dot color is the mean metric value across the four datasets, min–max normalized within each column, and dot size is rank within the column. The left bar is the inverse of the overall mean rank, and bar colors denote method categories. scECODA served as a cell-type composition baseline. Metric definitions are provided in Supplementary Methods 4, and values and ranks in Supplementary Data 1.

The second dataset comprised paired RNA and ATAC profiles of human left ventricular tissue from 22 specimens obtained from control donors and patients with cardiomyopathy or acute myocardial infarction (AMI) [55]. This dataset allowed us to assess SampleDisco’s ability to capture disease-associated variation among samples originating from the same tissue. In the unsupervised SampleDisco embedding, the two modalities were well mixed, with paired RNA and ATAC samples remaining close to each other (**Fig. 3C**). Samples from control donors occupied one side of the uniform manifold approximation and projection (UMAP) visualization [56], whereas AMI samples occupied the opposite side, with cardiomyopathy samples distributed from the center toward the AMI region (**Fig. 3D**). This arrangement is consistent with the biological gradient reported in the original study, in which FAP^+^/POSTN^+^ fibroblasts were scarce in donor hearts, more abundant in chronic cardiomyopathy, and most abundant following infarction, which was also accompanied by myeloid cell expansion [55].

The third and fourth datasets comprised paired RNA–ATAC profiles from the macula lutea and peripheral retina of the same 12 fetuses sampled at 70–165 days post-conception [57]. These developmental time-course datasets allowed us to assess whether SampleDisco could recover continuous changes in biological states during development. We analyzed the two tissues separately. In both unsupervised SampleDisco embeddings, RNA and ATAC samples were well mixed, and samples were organized according to developmental age (**Fig. 3E–H**). The rank correlation between pairwise sample embedding distances and absolute age differences, computed separately within each modality and then averaged across modalities, reached 0.86 for the macula lutea and 0.90 for the peripheral retina.

We next benchmarked SampleDisco against existing sample-level representation methods, treating the paired datasets as unpaired for all methods. We compared 14 methods: SampleDisco, PILOT [36], MUSTARD [58], QOT [39], MFA [40], GloScope [42], GEDI [45], scPoli [41], MrVI [38], SampleCLR [47], MOSAIC [59], scSLIDE [43], the cell-type composition baseline scECODA [49], and a naïve pseudobulk baseline with principal component analysis (PCA; **Supplementary Methods 3**). Because most competing methods require count or expression matrices as inputs and do not directly support cross-modal integration, we converted scATAC-seq profiles into gene activity scores to accommodate their input requirements. For each gene, the gene activity score summarizes chromatin accessibility in its genomic neighborhood and serves as a proxy for gene expression. We evaluated performance in three categories— modality effect removal, biological variation preservation, and cross-modal sample pairing—using six quantitative metrics (**Supplementary Methods 4**). Performance ranks were aggregated across metrics and datasets using a procedure adapted from a previous benchmark [60] (**Fig. 3I**). The six evaluation metrics quantify (1) local mixing of modalities, (2) modality-associated variation after accounting for biological labels, (3) biological label-associated variation after accounting for modality, (4) agreement between pairwise sample embedding distances and biological labels, (5) the normalized rank of the matched cross-modal sample among all other samples, and (6) the relative embedding distance between matched cross-modal samples. Metrics (1) and (2) assess modality effect removal, metrics (3) and (4) assess biological variation preservation, and metrics (5) and (6) assess cross-modal sample pairing accuracy.

Most competing methods exhibited a trade-off between modality effect removal and biological variation preservation. For example, MrVI ranked second in both modality effect removal and cross-modal sample pairing but seventh in biological variation preservation. Conversely, QOT and GloScope ranked second and third in biological variation preservation but twelfth and eleventh in modality effect removal, respectively. SampleDisco achieved the highest rank in all three evaluation categories, demonstrating its ability to harmonize samples across modalities while retaining biologically meaningful variation. It also achieved the best overall performance across the four datasets (mean rank of 1.125) and ranked first in each individual dataset. Detailed metric values and ranks are provided in **Supplementary Data 1**.

### 2.3 SampleDisco enables sample harmonization in unpaired multi-omics and single-modality cohorts

A primary application of SampleDisco is the integration of unpaired multi-omics data, in which different modalities are profiled in independent cohorts and samples are mapped into a shared embedding space for downstream analysis. To evaluate SampleDisco in this setting, we integrated an scRNA-seq PBMC compendium comprising 405 samples from 12 cohorts across 11 COVID-19 studies [61–71] with 26 scATAC-seq profiles from an independent study [72], yielding a total of 431 samples. Because donor correspondence between the RNA and ATAC cohorts was unavailable, cross-modal pairing accuracy could not be evaluated. Instead, we assessed the 14 methods in terms of batch effect removal, modality effect removal, and biological variation preservation, using study cohort as the batch variable and ordinal disease severity (healthy, mild, moderate, and severe) as the biological label (**Supplementary Methods 4**). The unsupervised SampleDisco embedding ranked first overall (mean rank of 2.17) and achieved the highest ranks in both batch and modality effect removal (**Fig. 4A**). In the space spanned by PC1 and PC2, ATAC samples were well integrated with RNA samples, which themselves exhibited strong mixing across study cohorts (**Fig. 4B,C**). In the same plane, sample embeddings were significantly associated with disease severity in both modalities, with canonical correlation analysis identifying similar severity-associated directions for RNA and ATAC samples (RNA: *r* = 0.64, permutation *P* = 0.001; ATAC: *r* = 0.57, permutation *P* = 0.022; **Fig. 4C**). We next examined healthy immune variation across the human lifespan using an independent multi-omics dataset [73]. The dataset comprised 167 donors profiled by scRNA-seq across five batches, including publicly available data from four studies [74– 77], and 23 donors profiled by snATAC-seq. Among the 14 methods, the unsupervised SampleDisco embedding again ranked first overall (mean rank of 2.17), tied with GEDI for first in batch effect removal, and ranked first in modality effect removal. For biological variation preservation, SampleDisco tied with PILOT and GloScope for third, behind scECODA and QOT (**Fig. 4D**). RNA samples were well mixed across batches throughout the embedding (**Fig. 4E**), while both RNA and ATAC samples exhibited a continuous age-associated gradient along PC1. Across all samples, the absolute correlation between PC1 and log_10_-transformed age was 0.81 (*P* = 0.001; **Fig. 4F**).

**Fig. 4.**
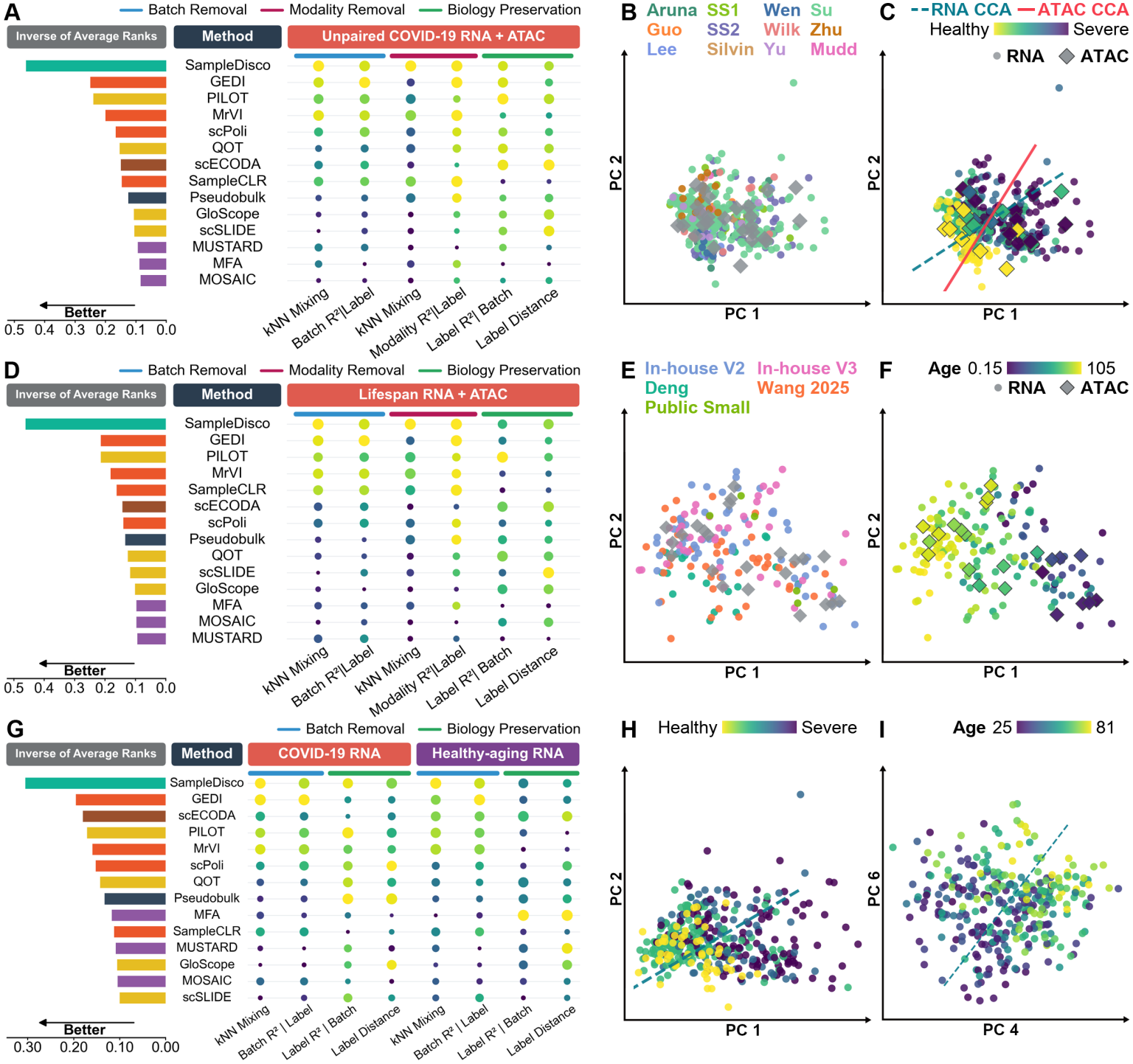
SampleDisco preserves biological structure across unpaired multi-omics and single-modality cohorts. (**A, D, G**) Benchmarks of 14 methods. (**A**) Unpaired COVID-19, comprising 431 samples (405 RNA samples and 26 ATAC samples from 25 blood draws), scored for batch removal, modality removal and biological variation preservation. (**D**) Lifespan, comprising 190 samples (167 RNA and 23 ATAC), scored for the same categories. (**G**) Single-modality RNA, comprising COVID-19 subsets of 25, 50, 100, 200 and 405 samples and 316 healthy-aging samples, scored for batch removal and biological variation preservation. Encodings follow Fig. 3I. In (**G**), COVID-19 dot values are means over the five cohort sizes. (**B, C**) PC1 and PC2 of the unpaired COVID-19 embedding, colored by cohort in (**B**) and by severity in (**C**) (yellow, healthy; dark purple, severe). (**E, F**) PC1 and PC2 of the lifespan embedding, colored by batch in (**E**) and by age from dark purple for younger to yellow for older on a logarithmic 0.15–105-year scale in (**F**). ATAC samples are diamonds in (**B, C, E, F**). In (**C**), the dashed teal and solid red lines are RNA and ATAC canonical-correlation directions fitted on PC1 and PC2. (**H**) PC1 and PC2 of the COVID-19 RNA-only embedding (405 samples), colored by severity as in (**C**). The dashed teal line is the canonical-correlation direction fitted on the plotted PCs. (**I**) PC4 and PC6 of the healthy-aging embedding (316 samples), colored by age from dark purple for younger to yellow for older over 25–81 years. The dashed teal line is the canonical-correlation direction fitted on the plotted PCs. This pair had the largest canonical correlation with age among all 45 pairs of the 10 components. Per-metric values and ranks are provided in Supplementary Data 1.

The same framework can also harmonize samples profiled within a single modality, where study and batch effects remain major obstacles to sample-level comparison. We therefore further benchmarked its performance on two single-modality datasets, evaluating batch effect removal and biological variation preservation. For the first dataset, the COVID-19 scRNA-seq compendium was subsampled to five dataset sizes ranging from 25 to 405 samples to evaluate performance at different scales. The second dataset comprised healthy-aging scRNA-seq profiles of 316 samples from 166 donors aged 25–81 years [78]. Across these evaluations, the unsupervised SampleDisco embedding ranked first overall (mean rank of 3.28; **Fig. 4G**).

For the COVID-19 data, embeddings constructed independently for RNA and ATAC samples captured disease severity-associated variation in both modalities (RNA: *r* = 0.53, **Fig. 4H**; ATAC: 26 samples, *r* = 0.72). In the healthy-aging dataset, PC4 and PC6 constituted the pair of embedding components most strongly associated with age. Within this two-dimensional space, the direction identified by canonical correlation analysis captured an age-associated gradient (*r* = 0.56, selection-adjusted *P* = 0.001; **Fig. 4I**).

SampleDisco also scaled efficiently to large cohorts. Using the same five COVID-19 RNA subsets (25–405 samples), we compared runtime and peak memory usage across methods (**Supplementary Fig. 2**). At 405 samples, SampleDisco’s GPU backend completed the analysis in 77 s, ranking third among the 14 methods behind only the cell-type composition baseline scECODA (26 s) and the pseudobulk baseline (34 s). The GPU backend was faster than the CPU backend for datasets of 200 or more samples, and its advantage grew with dataset size.

### 2.4 Longitudinal RNA–protein embeddings capture donor traits and within-donor immune changes

Beyond RNA and ATAC data, SampleDisco can integrate other omics modalities for which harmonized cell embeddings are available. To demonstrate this versatility, we analyzed data from the Sound Life Project [79]. In this longitudinal study, 96 healthy adults from two age groups (Young and Older) contributed 868 blood draws over approximately two years, including follow-up sampling after seasonal influenza vaccination. Each blood specimen was profiled using scRNA-seq and spectral flow cytometry, yielding a total of 1,736 samples (868 RNA and 868 protein). We first aligned RNA and protein cells using MaxFuse [29] and subsequently applied SampleDisco to construct a shared sample embedding from the harmonized cell embeddings (**Supplementary Methods 5**).

SampleDisco effectively mitigated modality effects, with RNA and protein samples well mixed in the sample embedding space and modality accounting for only a small fraction of embedding-wide variation (*R*^2^ = 0.020; **Fig. 5A**; component-wise associations in **Fig. 5H**). Samples from the six largest processing batches were also well mixed across both modalities (**Fig. 5B**). Notably, repeated blood draws from the same donor remained close in the embedding space across modalities and visits (**Fig. 5C**). Because RNA and protein measurements were obtained from different cells within the same blood specimens, we leveraged the known donor identities to assess cross-modal sample alignment. For 58.3% of RNA samples, at least one of their five nearest protein samples originated from the same donor, compared with 5.4% expected by chance (*P* = 0.001).

**Fig. 5.**
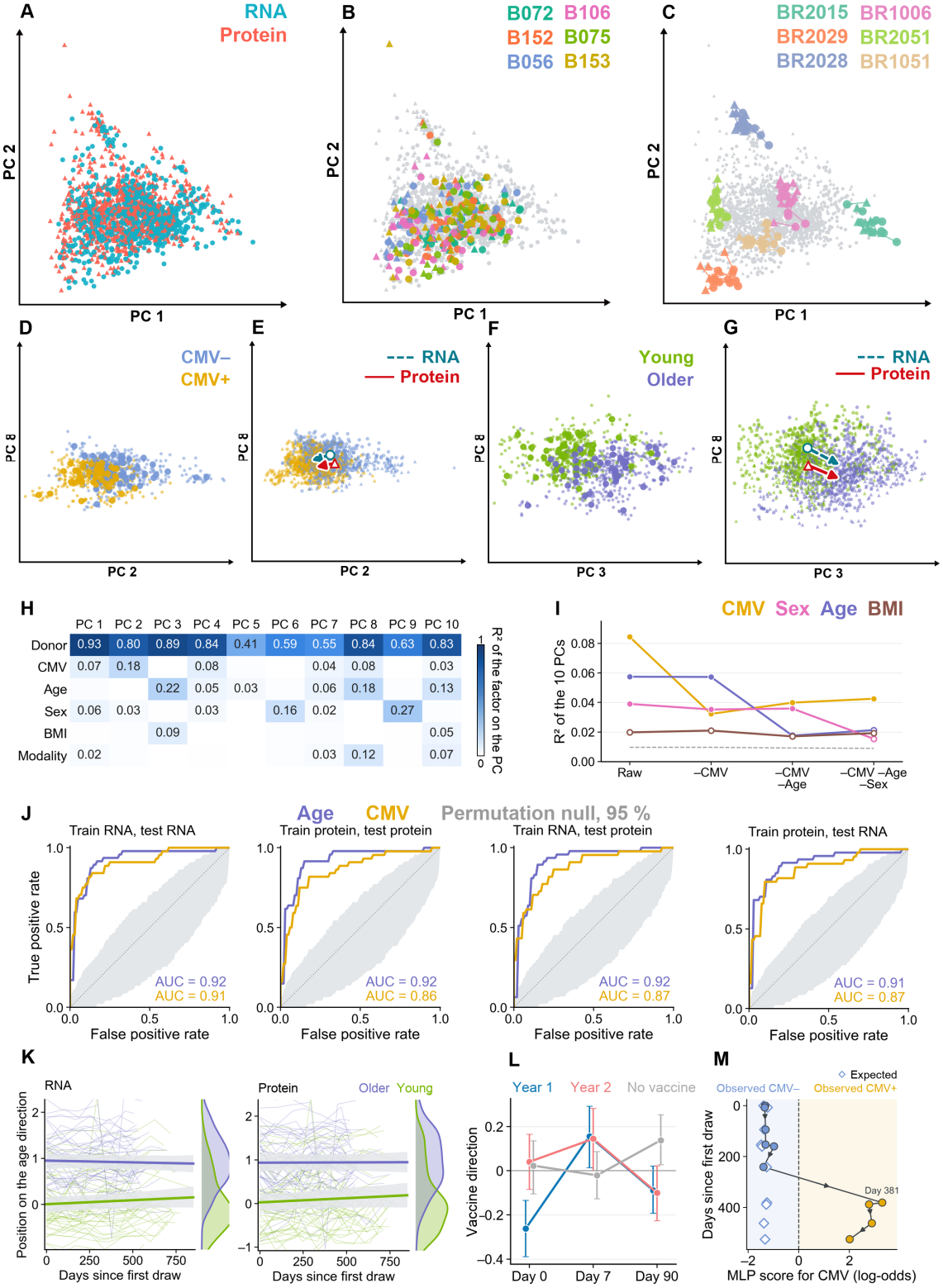
SampleDisco captures donor identity, traits and within-donor change in a longitudinal RNA–protein cohort. The cohort comprised 1,736 samples from 868 blood draws of 96 donors. In A–C, E and G, circles denote RNA samples and triangles protein samples. (**A**) PC1 and PC2 by modality. (**B**) PC1 and PC2 for the six largest processing batches, with others in gray. (**C**) PC1 and PC2 for six donors, with others in gray and lines joining samples from the same draw. (**D**) Draws (small) and donor means (large) by CMV serostatus on PC2 and PC8. (**E**) The same plane by assay, with class-center arrows. (**F**) Draws and donor means by age group on PC3 and PC8. (**G**) The same plane by assay, with class-center arrows. In E and G, open markers are the starting centers, with dashed teal arrows for RNA and solid red arrows for protein. (**H**) Per-component *R*^2^, with values shown at *R*^2^ *≥* 0.02. (**I**) Embedding-wide *R*^2^ during sequential covariate removal. The dashed line is the null mean and open markers indicate *P ≥* 0.05. (**J**) Donor-level receiver operating characteristic curves. Gray regions are 95% permutation-null envelopes and dotted diagonals mark chance. (**K**) RNA and protein age-direction positions over time. Lines show donors and group trends with 95% bands. (**L**) Donor-centered vaccination-direction positions. Points and bars are means and 95% bootstrap intervals. (**M**) BR1049 around the CMV change. The multilayer perceptron (MLP) score for CMV is plotted against days since first draw. The dashed line marks the decision boundary. Filled circles are observed draws joined chronologically, with color denoting the side of the boundary. Open diamonds show positions expected from the sample-fate model.

Association analysis of the unsupervised sample embedding with sample-level metadata enables the mapping of dominant sources of sample heterogeneity to their underlying biological factors. Beyond donor identity, cytomegalovirus (CMV) serostatus and age group were the recorded traits most strongly associated with the SampleDisco embedding. These associations were visualized using the embedding components with the strongest donor-level associations for each trait: PC2 and PC8 for CMV serostatus, and PC3 and PC8 for age group (**Fig. 5D,F**; sex-associated variation in **Supplementary Fig. 3**). Importantly, trait-associated variation was highly concordant across modalities. Using all 10 embedding components, the directions maximally correlated with each phenotype, estimated independently from RNA and protein samples through canonical correlation analysis, exhibited cosine similarities of 0.982 for CMV serostatus (negative to positive) and 0.946 for age group (Young to Older) (**Fig. 5E,G**).

Each sample simultaneously carries multiple demographic and clinical characteristics, and an effective unsupervised sample embedding should capture these diverse sources of biological variation. Component-wise association analysis demonstrated that SampleDisco achieved this goal: donor identity was associated with every embedding component, whereas CMV serostatus and age group exhibited their strongest associations with different components (**Fig. 5H**). Although the two traits were significantly associated with at least one common component at the blood-draw level, their associated directions in the embedding space were largely distinct (cosine similarity of +0.22), consistent with the original study’s finding that CMV infection and aging exert distinct effects on the immune system [79].

In practice, not all recorded sources of biological variation are relevant to a particular research question. SampleDisco therefore allows users to remove variation associated with specified covariates, facilitating focused investigation of other sources of sample heterogeneity. To illustrate this capability, we reran SampleDisco while sequentially incorporating biological traits as covariates for correction (**Supplementary Methods 5**). Correcting for CMV serostatus reduced its embedding-wide *R*^2^ from 0.084 to 0.032, while leaving the age-group association unchanged at 0.057. Subsequently correcting for age group reduced its embedding-wide *R*^2^ to 0.018 (**Fig. 5I**).

An important application of harmonized sample embeddings is sample-level label transfer, in which phenotype information from annotated reference samples is used to predict the phenotypes of unannotated query samples. To evaluate SampleDisco’s utility for this task, we performed donor-grouped cross-validation using a multilayer perceptron (MLP) classifier. All blood draws from the same donor were assigned exclusively to either the training or test set within each fold to prevent information leakage (**Supplementary Methods 5**). Within-modality prediction achieved areas under the receiver operating characteristic curve (AUCs) of 0.91 for CMV serostatus and 0.91 for age group using RNA data, and 0.86 and 0.91, respectively, using protein data.

Given the close alignment between modalities, we next assessed whether classifiers trained on one modality could predict phenotypes in the other. Cross-modal prediction achieved performance comparable to within-modality prediction, with AUCs of 0.87 for CMV serostatus and 0.90 for age group when training on RNA and testing on protein, and 0.86 and 0.90, respectively, when training on protein and testing on RNA (**Fig. 5J**). We additionally evaluated other cell-embedding-based sample representation methods using the same harmonized cell embeddings. Methods that do not rely on cell embeddings were excluded from this comparison because they do not directly accommodate protein data. SampleDisco achieved the highest mean AUC across the eight prediction tasks (0.881; **Supplementary Fig. 4**).

Reference sample embeddings can also facilitate the characterization of new longitudinal query samples. To demonstrate this application, we projected longitudinal samples from each query donor onto the Young-to-Older age-associated direction estimated using all remaining donors as the reference, without using the query donor’s age information. In this leave-one-donor-out analysis, blood draws from Young and Older query donors remained well separated along the age-associated direction, whereas repeated blood draws from the same donor remained close to one another (**Fig. 5K**). This observation is consistent with the persistence of age-associated immune differences reported in the original study [79], indicating that between-donor age-associated variation along this direction exceeds within-donor temporal variation.

We further used reference-derived embedding directions to characterize longitudinal responses to influenza vaccination. For each query donor, a vaccination-response direction was estimated from the Year 1 Day 0-to-Day 7 movement in the sample embedding space using all other donors as the reference (**Supplementary Methods 5**). Projecting longitudinal query samples onto this direction revealed a general pattern of post-vaccination movement by Day 7, followed by a return toward baseline by Day 90. The Day 7 response was significant in Year 1 but not in Year 2. By contrast, donors in the matched no-vaccination group exhibited little change through Day 7 (**Fig. 5L**). Relative to the matched no-vaccination interval, vaccination-associated effect sizes in Year 1, quantified as shifts along the vaccination-response direction, were 0.44 from Day 0 to Day 7 and *−* 0.32 from Day 7 to Day 90 (sign-flip test, *P* = 0.004 and *P* = 0.009, respectively). In Year 2, the initial response was weaker (0.14; *P* = 0.20), whereas the subsequent change was *−* 0.34 (*P* = 0.003). The observed Day 7 response following vaccination, together with its absence during the matched no-vaccination interval, is consistent with the longitudinal immune dynamics reported in the original study [79].

Finally, we examined whether the sample embedding could support the identification of atypical longitudinal changes. We constructed a sample-fate model that estimates the expected embedding position of a subsequent blood draw based on the query donor’s initial embedding position and temporal, seasonal, and visit-associated effects learned from the reference donors (**Supplementary Methods 5**). We applied this analysis to 88 donors with follow-up blood draws and ranked deviations of their observed trajectories from the corresponding predicted trajectories. Donor BR1049 exhibited a particularly large deviation along the CMV-associated direction. This donor’s observed trajectory was consistent with the expected trajectory through day 241 but subsequently shifted toward the CMV-positive region beginning on day 381 (**Fig. 5M**). This observation coincided with the CMV seroconversion documented for this Young participant in the original study, with the first positive test occurring at approximately day 380 [79]. This example illustrates the potential utility of longitudinal sample representations in a shared reference space for identifying unexpected changes in individual immune states that warrant further clinical investigation.

## 3 Discussion

In summary, SampleDisco provides a unified computational framework for harmonizing samples across modalities and studies in a shared embedding space. Across diverse benchmarks, SampleDisco achieved the best overall performance in mitigating unwanted technical effects while preserving biologically meaningful variation. The resulting sample embeddings enable a broad range of downstream analyses.

In practice, sample-level heterogeneity can arise from multiple biological factors. Because SampleDisco learns sample embeddings in an unsupervised manner, it makes no *a priori* assumption about which biological factor should dominate variation in the embedding space. Consequently, the predominant axes of variation may differ across datasets and biological contexts. When a major source of variation is not of primary scientific interest, SampleDisco allows users to remove variation associated with specified covariates, thereby facilitating focused investigation of the biological processes relevant to their research questions.

SampleDisco has several limitations. First, because SampleDisco relies on upstream cell-level embeddings, inaccuracies in cell-level integration may propagate to the sample embedding. Conversely, its modular design allows advances in cell-level integration to translate directly into improved sample representations without requiring changes to the sample-level framework. Other sample embedding methods may similarly benefit from improved cell-level integration. Providing competing methods with the same scGLUE cell embeddings generally improved their performance, although SampleDisco retained the highest overall benchmark rank (**Supplementary Data 1**). SampleDisco also achieved the highest mean phenotype prediction AUC when competing methods used the same MaxFuse cell embeddings (**Supplementary Fig. 4**). This modularity also provides a natural route for extending SampleDisco to tri-omics and higher-order multi-omics settings, provided that suitable cell-level integration methods can establish a shared representation across modalities.

A second limitation concerns the sources of sample heterogeneity captured by SampleDisco. Beyond cellular composition and within-cell-type molecular variation, samples may differ in cell–cell communication [80], cell-to-cell transcriptional variability [81], individual-specific gene co-expression patterns [82], and immune clonal structure [83]. Spatial omics introduces an additional dimension of heterogeneity through the organization of cells into spatial neighborhoods or niches, which cannot be fully captured by sample-wide cellular proportions [84–86]. Because SampleDisco integrates separately weighted representation blocks, these additional sources of variation could be incorporated as complementary blocks, enabling more comprehensive characterization of sample heterogeneity and providing a natural avenue for extension to spatial omics.

Together, our results highlight sample embedding as a distinct computational problem in population-scale single-cell analysis. By providing compact representations of sample-level biological variation, sample embeddings can support phenotype and response prediction, patient stratification [48], and comparison with reference atlases [87]. Looking forward, sample embeddings could provide patient- or donor-specific context for conditioning cell-level foundation models and virtual-cell frameworks [88, 89], analogous to the use of patient embeddings in T-cell response prediction [90]. As single-cell research expands from characterizing individual cells to understanding biological variation across samples and patients, we envision SampleDisco as a framework for connecting these complementary scales of biological organization.

## 4 Methods

### 4.1 SampleDisco problem formulation

SampleDisco operates on multi-sample single-cell datasets in which each cell is assigned to a sample. Throughout this study, a sample refers to a collection of single cells from a biological specimen profiled using a single omics modality (e.g., RNA or ATAC). In single-omics datasets, all samples are profiled using the same modality, whereas multi-omics datasets encompass samples profiled using different modalities. In paired multi-omics datasets, each specimen is profiled using multiple modalities, yielding multiple samples of shared biological origin (e.g., an RNA sample and an ATAC sample paired by their common specimen). In unpaired multi-omics datasets, each specimen is profiled using only one modality, yielding a single sample, with samples from different modalities originating from distinct specimens. The framework applies to all three settings, although its primary use case is unpaired multi-omics data.

Let *U* denote the set of samples, *i* index a cell profiled using a specific modality, and *u*_*i*_ denote the sample from which cell *i* originates. Let

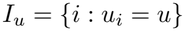

denote the set of cells belonging to sample *u∈ U* , with cell count *n*_*u*_ = |*I*_*u*_| .

Each cell *i* is characterized by a genome-wide molecular profile (e.g., a gene expression vector from RNA-seq or a chromatin accessibility vector from ATAC-seq) and, optionally, a set of covariates describing its omics modality, batch membership, and other relevant attributes. The goal of SampleDisco is to construct a sample embedding matrix

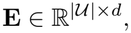

where each row **E**_*u*_ provides a *d*-dimensional representation of sample *u*. To construct **E**, SampleDisco first characterizes each sample in terms of multi-resolution cellular composition and reference-relative displacements of molecular profiles within coarse cell types, and then combines these complementary representations into a unified sample embedding.

### 4.2 Cell-level preprocessing and latent representations

Prior to constructing sample-level embeddings, cells must be harmonized in a shared cell-level embedding space. SampleDisco relies on two complementary cell embeddings designed to preserve distinct sources of variation: the composition embedding 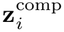 and the displacement embedding 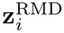. The composition embedding aims to capture cross-sample variation in cellular composition by aligning cells of the same type across samples while removing both biological and technical sources of sample-associated variation within each cell type. This embedding facilitates the unsupervised identification of cell clusters (as surrogates for cell types) and cellular anchors shared across samples. In contrast, the displacement embedding aims to capture cross-sample variation in molecular profiles (e.g., gene expression) within each cell type. It corrects only for user-specified technical covariates (e.g., study cohort and omics modality), thereby retaining sample-associated biological variation within each cell type.

For the integration of RNA and ATAC data, SampleDisco provides a preprocessing pipeline that, following quality control and feature selection, applies PCA to RNA data and latent semantic indexing (LSI) to term frequency–inverse document frequency (TF-IDF)-transformed ATAC data to obtain low-dimensional cell representations. Cells from both modalities are subsequently integrated using scGLUE v0.3.2 [23] and Harmony [33]. The displacement embedding is constructed using scGLUE, incorporating modality and study/batch labels and other user-specified technical covariates to remove unwanted technical variation. Sample labels are deliberately excluded to preserve sample-associated biological variation. The composition embedding is then obtained by applying Harmony to the displacement embedding, using sample labels as batch indicators to remove residual sample-associated variation within cell types.

For the integration of other modalities, SampleDisco accepts user-provided cell embeddings as input. For example, to integrate RNA and protein data, SampleDisco uses cell embeddings generated by MaxFuse [29]. MaxFuse constructs a harmonized cell embedding across RNA and protein modalities without incorporating sample labels, thereby preserving sample-associated biological variation. This embedding serves as the displacement embedding. As in RNA–ATAC integration, the composition embedding is subsequently constructed by applying Harmony [33] to the displacement embedding to remove sample-associated variation within cell types.

Dataset-specific preprocessing and integration procedures are detailed in **Supplementary Methods 1**. The covariates used for correction are recorded in the processed data objects and reported for each dataset in **Supplementary Table 1**.

### 4.3 Multi-resolution cellular composition

Using the composition embedding, SampleDisco identifies cell clusters through unsupervised clustering and represents each sample as an empirical distribution over these clusters. To capture compositional variation at different levels of cellular granularity, clusters are defined at coarse, medium, and fine resolutions. This multi-resolution approach captures variation ranging from changes in the abundance of major cell types to subtle differences in local occupancy within the cell embedding space.

We define three composition blocks,

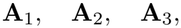

corresponding to coarse, medium, and fine cellular resolutions, respectively. All three blocks share a common formulation. At resolution *r*, each cell *i* is assigned a vector

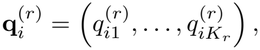

where *K*_*r*_ is the number of cell clusters at resolution *r*, and 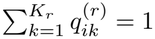. The sample-level composition is obtained by averaging cell-level assignments across all cells within a sample:

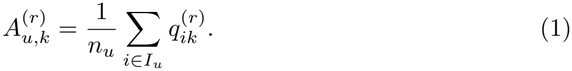

Each row of **A**_*r*_ thus represents the distribution of cells in a sample across clusters at resolution *r*.

At the coarse resolution (*r* = 1), clusters serve as surrogates for major cell types. Let *c*_*i*_ denote the coarse cell-type label of cell *i*. We define

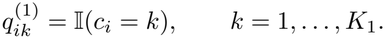

The resulting block **A**_1_ provides an interpretable summary of cell-type composition. At the medium and fine resolutions, SampleDisco applies mini-batch *k*-means clustering, as implemented in scikit-learn v1.6.1 [91], to the composition embedding 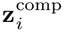 to obtain cluster centers

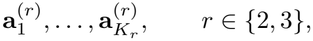

which we refer to as anchors. Each cell is then assigned to these anchors through soft assignment using a Gaussian radial basis function:

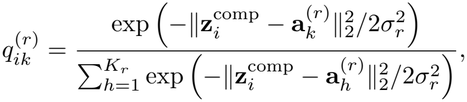

where *σ*_*r*_ is a bandwidth parameter controlling the locality of the assignment. The resulting blocks **A**_2_ and **A**_3_ represent soft distributions over medium- and fine-resolution anchors, respectively. Together, **A**_1_, **A**_2_, and **A**_3_ provide complementary descriptions of cellular composition at multiple resolutions.

SampleDisco used the Leiden algorithm [92] with a resolution parameter of 0.8 to define coarse clusters in each dataset, except for the longitudinal cohort, for which we used the 27 cell types annotated in the original study [79] (**Supplementary Methods 5**). By default, the numbers of medium- and fine-resolution anchors are set to 120 and 300, respectively, but can be customized by users. At each anchor-based resolution, SampleDisco sets *σ*_*r*_ to the median Euclidean distance between cells and anchors. The values of *K*_1_, *K*_2_, and *K*_3_ used for each dataset are reported in **Supplementary Table 1**.

### 4.4 Reference-relative mean displacement

Cellular composition characterizes variation in cell-type abundance but does not explicitly capture shifts in molecular profiles within individual cell types. To capture the latter, SampleDisco introduces reference-relative mean displacement (RMD). Each cell’s molecular profile is represented by its position in the displacement embedding. For a given sample and cell type, RMD quantifies the displacement of the mean latent position of cells relative to a reference constructed from comparable samples. RMD thus captures sample-specific molecular shifts within a cell type rather than the absolute position of the cell type in the embedding space.

RMD is computed exclusively at the coarse cell-type resolution to improve estimation stability. Medium- and fine-resolution clusters may contain few cells from individual samples, rendering their displacement estimates sensitive to sampling noise. Coarse cell types generally provide larger cell populations for more robust estimation of sample-specific molecular shifts.

For each sample *u* and coarse cell type *k*, SampleDisco computes the mean latent position in the displacement embedding 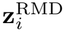:

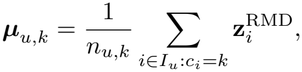

where *n*_*u,k*_ is the number of cells of type *k* in sample *u*. Let *g*(*u*) denote the comparison group to which sample *u* belongs. SampleDisco constructs a leave-one-out reference using all other samples within the same comparison group. The reference mean is computed as

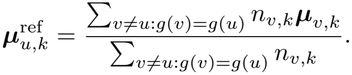

The reference-relative mean displacement of sample *u* within cell type *k* is then defined as

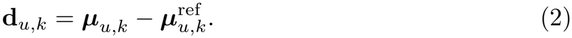

Leave-one-out referencing enables more accurate and comparable estimation of sample-specific displacements. Because study or batch sizes can vary substantially, a sample in a smaller comparison group tends to account for a larger fraction *p*_*u,k*_ of the group’s cells of type *k*:

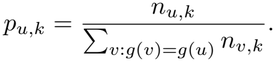

Including the target sample in its own reference would attenuate its estimated displacement by a factor of 1 − *p*_*u,k*_, potentially causing equivalent biological shifts to appear smaller in samples from smaller comparison groups. Leave-one-out referencing avoids this attenuation and improves the comparability of displacement estimates across groups.

The comparison groups determine which samples constitute an appropriate reference. For example, in multi-omics analyses, one can group samples by modality, with all samples profiled using the same modality assigned to a common group, thereby preventing systematic modality-specific shifts from being interpreted as sample-specific molecular variation. In single-omics analyses, one can compare each sample with other samples from the same sequencing batch or study. This construction assumes that each comparison group is associated with a group-specific offset and that groups do not differ systematically with respect to the biological variation of interest. Referencing each sample against comparable samples removes the group-specific offset, allowing the resulting displacement to capture relative biological variation within each group. SampleDisco allows users to define comparison groups. In this study, comparison groups were defined by the technical batch or study labels used for cell-level integration in single-omics datasets and by modality in multi-omics datasets.

To account for the lower estimation precision associated with sparsely represented cell types, SampleDisco applies a count-based reliability weight. For each cell type *k*, the reliability weight for sample *u* is defined as

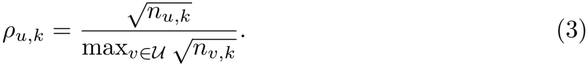

The reliability-weighted displacement is then

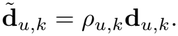

Within each cell type, this weighting scheme assigns greater weight to displacement estimates supported by larger numbers of cells while downweighting less reliable estimates from samples with sparse cell populations. Conceptually, this approach resembles Bayesian shrinkage estimation, in which estimates are shrunk toward zero, with the degree of shrinkage determined by the strength of the supporting evidence in the data.

For each coarse cell type, SampleDisco applies PCA to the matrix of reliability-weighted displacements across samples:

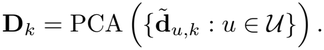

The number of principal components retained for each cell type is user-configurable, with the settings used in this study reported in **Supplementary Table 1**. Cell types whose reliability-weighted displacement matrices exhibit negligible variation (standard deviation below 10^*−*8^) are excluded from subsequent analysis.

Finally, the RMD block is constructed by concatenating the dimension-reduced displacement matrices across retained coarse cell types:

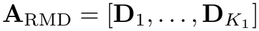

where excluded cell types are omitted from the concatenation.

### 4.5 Sample embedding construction via block normalization and weighted fusion

To construct the final sample embedding, SampleDisco integrates multi-resolution cellular composition and RMD representations. Because the composition and RMD blocks differ in dimensionality and scale, SampleDisco normalizes each block prior to fusion. Let

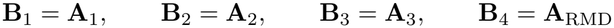

denote the four representation blocks. For each block 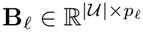, SampleDisco first centers each column:

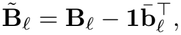

where 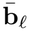 is the vector of column means. The centered block is then rescaled to a target Frobenius norm:

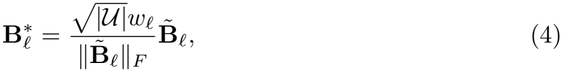

where *w*_*ℓ*_ controls the relative contribution of block *ℓ* to the fused representation. This normalization prevents individual blocks from dominating the fused representation solely because of differences in dimensionality or scale.

For the composition blocks, SampleDisco uses resolution-aware weights,

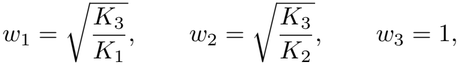

so that coarse and medium composition summaries remain comparable to the fine-resolution block after normalization. The RMD block is assigned a user-configurable weight, *w*_4_ = *w*_RMD_. By default,

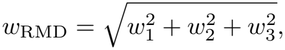

such that the RMD block and the three composition blocks collectively contribute equally to the total variance of the fused representation prior to PCA below. This default weighting scheme was used for all analyses in this study unless otherwise specified, with dataset-specific settings and exceptions reported in **Supplementary Table 1**. The RMD weight controls the relative importance of compositional variation and within-cell-type molecular variation in the sample embedding.

The normalized and weighted blocks are concatenated into a joint feature matrix:

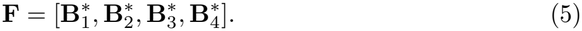

SampleDisco subsequently applies PCA to **F** to obtain a unified, low-dimensional sample embedding:

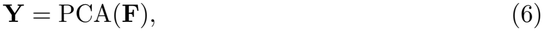

retaining the user-specified number of principal components *d*.

To mitigate residual sample-level batch or modality effects, SampleDisco further applies Harmony correction to **Y** when needed, with linear regression as a fallback.

The resulting matrix **E** *∈* ℝ ^|*U*|*×d*^ constitutes the final SampleDisco embedding.

### 4.6 Sample-level association analysis

When sample-level metadata are available, they can facilitate the interpretation of sample embeddings constructed in an unsupervised manner. To this end, SampleDisco quantifies the association between each embedding dimension and each available sample-level metadata variable. For embedding component **E**_*·j*_ and metadata variable *v*, SampleDisco fits an ordinary least-squares regression model:

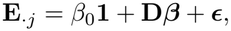

where **D** is the design matrix associated with the metadata variable. Continuous variables are encoded as numeric covariates, whereas categorical variables are encoded using one-hot indicators, with one reference level omitted to ensure identifiability.

The strength of association is quantified by the proportion of variance in the embedding component explained by the metadata variable:

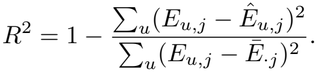

For continuous variables, *R*^2^ is equivalent to the squared Pearson correlation coefficient, whereas for categorical variables, it corresponds to the one-way analysis-of-variance effect size (*η*^2^). Statistical significance is assessed by permuting the metadata variable across samples, refitting the regression model, and comparing the observed *R*^2^ with its empirical null distribution. The resulting *P* values are adjusted for multiple testing to control the false discovery rate (FDR).

### 4.7 Sample distance calculation

Sample embeddings provide a basis for quantifying pairwise distances between samples. SampleDisco supports both vector-based and distribution-based distance measures. Given sample embedding vectors **E**_*u*_, vector-based distances are computed using SciPy v1.14.1 [93], with available metrics including Euclidean, Minkowski, Manhattan, Chebyshev, cosine, correlation, Canberra, Bray–Curtis, and squared Euclidean distances. For sample representations expressed as probability distributions, SampleDisco additionally supports Earth Mover’s Distance, chi-square distance, and Jensen–Shannon divergence.

### 4.8 Sample-level label transfer and phenotype prediction

Sample embeddings enable a wide range of downstream analyses, several of which are implemented in the SampleDisco package.

When a reference dataset with annotated sample phenotypes is available, SampleDisco enables phenotype prediction in an unannotated query dataset through sample-level label transfer. To this end, SampleDisco first maps samples from both datasets into a shared embedding space and then trains a prediction model using the labeled reference samples. By default, SampleDisco uses a multilayer perceptron with a single hidden layer of 100 ReLU units, a sigmoid output activation, the Adam optimizer, and an L2 regularization coefficient of 10. Alternatively, SampleDisco supports a *k*-nearest-neighbor classifier for label transfer. The trained model is subsequently applied to the query samples to predict their phenotypes based on their sample embeddings.

To evaluate predictive performance, we performed five-fold stratified cross-validation and computed the area under the receiver operating characteristic curve (AUC) using out-of-fold predictions. When a donor contributed multiple specimens, all specimens from that donor were assigned to the same fold to prevent information leakage. This procedure was used to generate the predictions presented in **Fig. 5J**. Longitudinal fate prediction constitutes a separate analysis, as described in **Supplementary Methods 5** and illustrated in **Fig. 5M**.

### 4.9 Benchmark design and evaluation

The benchmark methods, evaluation metrics, and ranking procedures are detailed in **Supplementary Methods 3–4**. All metric values and corresponding ranks are provided in **Supplementary Data 1**.

### 4.10 Software implementation

All stochastic operations in SampleDisco used a fixed random seed of 42. Random seeds used in the evaluation are reported in **Supplementary Methods 4 and 5**, and dataset-specific parameter settings are provided in **Supplementary Table 1**.

Analyses were performed using Python 3.10, Scanpy v1.11.4 [9], AnnData v0.10.9 [94], and scikit-learn v1.6.1 [91]. Harmony correction was performed using harmonypy [95, 96]. RNA and protein data were jointly embedded at the cell level using MaxFuse v0.0.2 [29], and the resulting cell embeddings were used by SampleDisco to construct sample embeddings. Cell-level Harmony correction for the paired datasets, the Sound Life composition embeddings, and longitudinal covariate-removal analyses was performed using harmony-pytorch v0.1.8, a PyTorch implementation of Harmony [33].

SampleDisco supports both CPU and GPU backends. The GPU backend leverages rapids_singlecell v0.13.1 [97] for accelerated preprocessing and clustering, and uses GPU-accelerated implementations of soft assignment and PCA when available. To facilitate reproducibility, the final sample embedding, selected parameters, block weights, and preprocessing settings are stored in the processed AnnData object.

## 5 Statistics and reproducibility

All datasets analyzed in this study have been published previously and are publicly available. No new biological samples were collected, and no statistical methods were used to predetermine sample size. Quality-control thresholds, feature selection, and the integration procedure applied to each dataset are given in Supplementary Methods 1, and the resulting sample and cell counts are reported in Supplementary Table 1.

Samples are the units of analysis throughout. In multi-omics analyses a specimen profiled in both modalities contributes two samples, one per modality, and cross-modal comparisons are made between these two samples rather than between merged profiles. In the longitudinal RNA–protein cohort, each specimen (blood draw) contributes one sample per assay, and donor is the unit of inference. Statistical tests, units of analysis and multiple-testing corrections are reported with each result. Where donors contributed repeated specimens, association and Sound Life resampling used donors (**Methods** and Supplementary Methods 4 and 5). Permutation, sign-flip and bootstrap procedures used 1,000 resamples. Permutation *P* values were calculated as (*b* + 1)*/*(*B* + 1), where *b* is the number of permuted statistics at least as extreme as the observed statistic and *B* is the number of permutations; with 1,000 permutations, the smallest attainable value is reported as *P* = 0.001.

Random seeds and software versions are reported in Section 4.

## Acknowledgements

The authors gratefully acknowledge the computational support provided by the Joint High Performance Computing Exchange (JHPCE) and Advanced Research Computing (ARCH) at Johns Hopkins University.

## Declarations

### Data availability

All datasets analyzed in this study were previously published. ENCODE multiome data are available through the ENCODE portal [51]. scBloodNL is available under controlled access at EGA (EGAS00001005376), with count matrices at eqtlgen.org [54]. Heart multiome data are in GEO under GSE218392 and GSE270788 [55]. Fetal retina and lutea data are under GSE268630 and SRP510712 [57]. COVID-19 RNA data are available under E-MTAB-9357 [61], EGAS00001004571 (controlled access) [62], GSE149689 [63], CNP0001102 [64], GSE150728 [65], GSE155673 [66], CRA002572 [67], HRA000069 and EGAS00001003449 (controlled access) [68], PRJNA630932 [69], GSE150861 [70] and E-MTAB-9221 [71]. COVID-19 scATAC-seq data are under GSE174072 and PRJNA728100 [72]. Lifespan data are under GSE233321 [73, 98] and controlled-access dbGaP phs003259.v1.p1, with public components syn61609846 and HRA009014 [74], GSE231906 [75], GSE168732 [76] and GSE206295 [77]. Healthy-aging data are under Synapse syn49637038 and HCA project 896f377c-8e88-463e-82b0-b2a5409d6fe4 [78]. Sound Life data are available through HISE (DOI 10.57785/bn17-3h16), GEO GSE271896 and controlled-access dbGaP phs003841.v1.p1 [99, 100]. The demonstration dataset is available from Zenodo under CC-BY-4.0 at concept DOI 10.5281/zenodo.22549610 [101].

### Code availability

SampleDisco is available as the `sampledisco` package on PyPI (version 0.10.0). Source code is available at github.com/J041120h/SampleDisco [102], and documentation and tutorials are available at https://j041120h.github.io/SampleDisco_tutorial/.

### Author contributions

Conceptualization: H. Ji; Methodology: H. Jiang, H. Ji; Software development: H. Jiang; Data analysis: H. Jiang; Interpretation of results: H. Jiang, H. Ji; Manuscript writing: H. Jiang, H. Ji; Funding acquisition: H. Ji; Supervision: H. Ji.

## References

[1] Tang, F. et al. mRNA-Seq whole-transcriptome analysis of a single cell. Nat. Methods 6, 377–382 (2009).

[2] Papalexi, E. & Satija, R. Single-cell RNA sequencing to explore immune cell heterogeneity. Nat. Rev. Immunol. 18, 35–45 (2018).

[3] Zeng, Q. et al. Understanding tumour endothelial cell heterogeneity and function from single-cell omics. Nat. Rev. Cancer 23, 544–564 (2023).

[4] Cohn, R. L., Gasek, N. S., Kuchel, G. A. & Xu, M. The heterogeneity of cellular senescence: insights at the single-cell level. Trends Cell Biol. 33, 9–17 (2023).

[5] Navin, N. et al. Tumour evolution inferred by single-cell sequencing. Nature 472, 90–94 (2011).

[6] Trapnell, C. Defining cell types and states with single-cell genomics. Genome Res. 25, 1491–1498 (2015).

[7] Hormoz, S. et al. Inferring cell-state transition dynamics from lineage trees and endpoint single-cell measurements. Cell Syst. 3, 419–433.e8 (2016).

[8] Li, Y. et al. Single-cell transcriptome analysis reveals dynamic cell populations and differential gene expression patterns in control and aneurysmal human aortic tissue. Circulation 142, 1374–1388 (2020).

[9] Wolf, F. A., Angerer, P. & Theis, F. J. SCANPY: large-scale single-cell gene expression data analysis. Genome Biol. 19, 15 (2018).

[10] Domínguez Conde, C. et al. Cross-tissue immune cell analysis reveals tissue-specific features in humans. Science 376, eabl5197 (2022).

[11] Ji, Z. & Ji, H. TSCAN: Pseudo-time reconstruction and evaluation in single-cell RNA-seq analysis. Nucleic Acids Res. 44, e117–e117 (2016).

[12] Wang, T., Li, B., Nelson, C. E. & Nabavi, S. Comparative analysis of differential gene expression analysis tools for single-cell RNA sequencing data. BMC Bioinformatics 20, 40 (2019).

[13] Dal Molin, A., Baruzzo, G. & Di Camillo, B. Single-cell RNA-sequencing: assessment of differential expression analysis methods. Front. Genet. 8, 62 (2017).

[14] Dann, E., Henderson, N. C., Teichmann, S. A., Morgan, M. D. & Marioni, J. C. Differential abundance testing on single-cell data using k-nearest neighbor graphs. Nat. Biotechnol. 40, 245–253 (2022).

[15] Büttner, M., Ostner, J., Müller, C. L., Theis, F. J. & Schubert, B. scCODA is a Bayesian model for compositional single-cell data analysis. Nat. Commun. 12, 6876 (2021).

[16] Wang, D. & Bodovitz, S. Single cell analysis: the new frontier in ‘omics’. Trends Biotechnol. 28, 281–290 (2010).

[17] Baysoy, A., Bai, Z., Satija, R. & Fan, R. The technological landscape and applications of single-cell multi-omics. Nat. Rev. Mol. Cell Biol. 24, 695–713 (2023).

[18] Buenrostro, J. D. et al. Single-cell chromatin accessibility reveals principles of regulatory variation. Nature 523, 486–490 (2015).

[19] Diop, M. et al. Single-cell omics technologies – fundamentals on how to create single-cell looking glasses for reproductive health. Am. J. Obstet. Gynecol. 232, S1–S20 (2025).

[20] Stoeckius, M. et al. Simultaneous epitope and transcriptome measurement in single cells. Nat. Methods 14, 865–868 (2017).

[21] Peterson, V. M. et al. Multiplexed quantification of proteins and transcripts in single cells. Nat. Biotechnol. 35, 936–939 (2017).

[22] Park, L. M., Lannigan, J. & Jaimes, M. C. OMIP-069: forty-color full spectrum flow cytometry panel for deep immunophenotyping of major cell subsets in human peripheral blood. Cytometry A 97, 1044–1051 (2020).

[23] Cao, Z.-J. & Gao, G. Multi-omics single-cell data integration and regulatory inference with graph-linked embedding. Nat. Biotechnol. 40, 1458–1466 (2022).

[24] Hao, Y. et al. Integrated analysis of multimodal single-cell data. Cell 184, 3573–3587.e29 (2021).

[25] Argelaguet, R. et al. MOFA+: a statistical framework for comprehensive integration of multi-modal single-cell data. Genome Biol. 21, 111 (2020).

[26] Gayoso, A. et al. Joint probabilistic modeling of single-cell multi-omic data with totalVI. Nat. Methods 18, 272–282 (2021).

[27] Ashuach, T. et al. MultiVI: deep generative model for the integration of multimodal data. Nat. Methods 20, 1222–1231 (2023).

[28] Hao, Y. et al. Dictionary learning for integrative, multimodal and scalable single-cell analysis. Nat. Biotechnol. 42, 293–304 (2024).

[29] Chen, S. et al. Integration of spatial and single-cell data across modalities with weakly linked features. Nat. Biotechnol. 42, 1096–1106 (2024).

[30] He, Z. et al. Mosaic integration and knowledge transfer of single-cell multimodal data with MIDAS. Nat. Biotechnol. 42, 1594–1605 (2024).

[31] Regev, A. et al. The Human Cell Atlas. eLife 6, e27041 (2017).

[32] Tabula Sapiens Consortium et al. The Tabula Sapiens: a multiple-organ, single-cell transcriptomic atlas of humans. Science 376, eabl4896 (2022).

[33] Korsunsky, I. et al. Fast, sensitive and accurate integration of single-cell data with Harmony. Nat. Methods 16, 1289–1296 (2019).

[34] Zhou, Y. et al. Accurate integration of multiple heterogeneous single-cell RNA-seq data sets by learning contrastive biological variation. Genome Res. 33, 750–762 (2023).

[35] Adey, A. C. Integration of single-cell genomics datasets. Cell 177, 1677–1679 (2019).

[36] Joodaki, M. et al. Detection of patient-level distances from single cell genomics and pathomics data with optimal transport (PILOT). Mol. Syst. Biol. 20, 57–74 (2024).

[37] Chen, W. S. et al. Uncovering axes of variation among single-cell cancer specimens. Nat. Methods 17, 302–310 (2020).

[38] Boyeau, P. et al. Deep generative modeling of sample-level heterogeneity in single-cell genomics. Nat. Methods 22, 2264–2274 (2025).

[39] Wang, Z. et al. QOT: quantized optimal transport for sample-level distance matrix in single-cell omics. Brief. Bioinform. 26, bbae713 (2025).

[40] Ramirez Flores, R. O., Lanzer, J. D., Dimitrov, D., Velten, B. & Saez-Rodriguez, J. Multicellular factor analysis of single-cell data for a tissue-centric understanding of disease. eLife 12, e93161 (2023).

[41] De Donno, C. et al. Population-level integration of single-cell datasets enables multi-scale analysis across samples. Nat. Methods 20, 1683–1692 (2023).

[42] Wang, H., Torous, W., Gong, B. & Purdom, E. Visualizing scRNA-Seq data at population scale with GloScope. Genome Biol. 25, 259 (2024).

[43] Jiang, L. et al. Reconstructing developmental and disease progression with sample-level embeddings. Cell (2026).

[44] Reshef, Y. A. et al. Co-varying neighborhood analysis identifies cell populations associated with phenotypes of interest from single-cell transcriptomics. Nat. Biotechnol. 40, 355–363 (2022).

[45] Madrigal, A., Lu, T., Soto, L. M. & Najafabadi, H. S. A unified model for interpretable latent embedding of multi-sample, multi-condition single-cell data. Nat. Commun. 15, 6573 (2024).

[46] Mitchel, J. et al. Coordinated, multicellular patterns of transcriptional variation that stratify patient cohorts are revealed by tensor decomposition. Nat. Biotechnol. 43, 1192–1201 (2025).

[47] Shitov, V. et al. Great patients embed alike: contrastive learning for sample representation from single-cell data. Preprint at https://openreview.net/forum?id=0eenZ5FvH1 (2025).

[48] Liu, T. et al. Learning multi-cellular representations of single-cell transcriptomics data enables characterization of patient-level disease states. Cell Syst. 17, 101570 (2026).

[49] Halter, C., Andreatta, M. & Carmona, S. J. Cell type composition drives patient stratification in single-cell RNA-seq cohorts. Preprint at 10.64898/2026.03.27.714811 (2026).

[50] ENCODE Project Consortium et al. Expanded encyclopaedias of DNA elements in the human and mouse genomes. Nature 583, 699–710 (2020).

[51] Luo, Y. et al. New developments on the Encyclopedia of DNA Elements (ENCODE) data portal. Nucleic Acids Res. 48, D882–D889 (2020).

[52] Breschi, A. et al. A limited set of transcriptional programs define major cell types. Genome Res. 30, 1047–1059 (2020).

[53] Karlsson, M. et al. A single-cell type transcriptomics map of human tissues. Sci. Adv. 7, eabh2169 (2021).

[54] Oelen, R. et al. Single-cell RNA-sequencing of peripheral blood mononu-clear cells reveals widespread, context-specific gene expression regulation upon pathogenic exposure. Nat. Commun. 13, 3267 (2022).

[55] Amrute, J. M. et al. Targeting immune–fibroblast cell communication in heart failure. Nature 635, 423–433 (2024).

[56] McInnes, L., Healy, J. & Melville, J. UMAP: uniform manifold approximation and projection for dimension reduction. Preprint at https://arxiv.org/abs/1802.03426 (2018).

[57] Zuo, Z. et al. Single cell dual-omic atlas of the human developing retina. Nat. Commun. 15, 6792 (2024).

[58] Zhuang, H. et al. Trajectory-guided dimensionality reduction for multi-sample single-cell RNA-seq data reveals biologically relevant sample-level heterogeneity. Bioinformatics 42, btag192 (2026).

[59] Lu, C., Kluger, Y. & Ma, R. MOSAIC: a spectral framework for integrative phenotypic characterization using population-level single-cell multi-omics. Preprint at 10.64898/2026.02.10.705077 (2026).

[60] Zhao, R. et al. A systematic evaluation of highly variable gene selection methods for single-cell RNA-sequencing. Genome Biol. 26, 424 (2025).

[61] Su, Y. et al. Multi-omics resolves a sharp disease-state shift between mild and moderate COVID-19. Cell 183, 1479–1495.e20 (2020).

[62] Schulte-Schrepping, J. et al. Severe COVID-19 is marked by a dysregulated myeloid cell compartment. Cell 182, 1419–1440.e23 (2020).

[63] Lee, J. S. et al. Immunophenotyping of COVID-19 and influenza highlights the role of type I interferons in development of severe COVID-19. Sci. Immunol. 5, eabd1554 (2020).

[64] Zhu, L. et al. Single-cell sequencing of peripheral mononuclear cells reveals distinct immune response landscapes of COVID-19 and influenza patients. Immunity 53, 685–696.e3 (2020).

[65] Wilk, A. J. et al. A single-cell atlas of the peripheral immune response in patients with severe COVID-19. Nat. Med. 26, 1070–1076 (2020).

[66] Arunachalam, P. S. et al. Systems biological assessment of immunity to mild versus severe COVID-19 infection in humans. Science 369, 1210–1220 (2020).

[67] Yu, K. et al. Dysregulated adaptive immune response contributes to severe COVID-19. Cell Res. 30, 814–816 (2020).

[68] Wen, W. et al. Immune cell profiling of COVID-19 patients in the recovery stage by single-cell sequencing. Cell Discov. 6, 31 (2020).

[69] Mudd, P. A. et al. Distinct inflammatory profiles distinguish COVID-19 from influenza with limited contributions from cytokine storm. Sci. Adv. 6, eabe3024 (2020).

[70] Guo, C. et al. Single-cell analysis of two severe COVID-19 patients reveals a monocyte-associated and tocilizumab-responding cytokine storm. Nat. Commun. 11, 3924 (2020).

[71] Silvin, A. et al. Elevated calprotectin and abnormal myeloid cell subsets discriminate severe from mild COVID-19. Cell 182, 1401–1418.e18 (2020).

[72] Wilk, A. J. et al. Multi-omic profiling reveals widespread dysregulation of innate immunity and hematopoiesis in COVID-19. J. Exp. Med. 218, e20210582 (2021).

[73] Nehar-Belaid, D. et al. Single-cell map of the healthy human immune system across the lifespan reveals unique infant immune signatures. Nat. Commun. 17, 7545 (2026).

[74] Wang, Y. et al. Integrating single-cell RNA and T cell/B cell receptor sequencing with mass cytometry reveals dynamic trajectories of human peripheral immune cells from birth to old age. Nat. Immunol. 26, 308–322 (2025).

[75] Deng, Y. et al. Single-cell analysis of human thymus and peripheral blood unveils the dynamics of T cell development and aging. Nat. Aging 5, 2494–2513 (2025).

[76] Wang, Z. et al. Single-cell RNA sequencing of peripheral blood mononuclear cells from acute Kawasaki disease patients. Nat. Commun. 12, 5444 (2021).

[77] Zhong, J. et al. Single-cell RNA sequencing reveals the molecular features of peripheral blood immune cells in children, adults and centenarians. Front. Immunol. 13, 1081889 (2023).

[78] Terekhova, M. et al. Single-cell atlas of healthy human blood unveils age-related loss of NKG2C^+^ GZMB^−^CD8^+^ memory T cells and accumulation of type 2 memory T cells. Immunity 56, 2836–2854.e9 (2023).

[79] Gong, Q. et al. Multi-omic profiling reveals age-related immune dynamics in healthy adults. Nature 648, 696–706 (2025).

[80] Armingol, E. et al. Context-aware deconvolution of cell–cell communication with Tensor-cell2cell. Nat. Commun. 13, 3665 (2022).

[81] Martinez-Jimenez, C. P. et al. Aging increases cell-to-cell transcriptional variability upon immune stimulation. Science 355, 1433–1436 (2017).

[82] van der Wijst, M. G. P. et al. Single-cell RNA sequencing identifies celltype-specific cis-eQTLs and co-expression QTLs. Nat. Genet. 50, 493–497 (2018).

[83] Stephenson, E. et al. Single-cell multi-omics analysis of the immune response in COVID-19. Nat. Med. 27, 904–916 (2021).

[84] Schürch, C. M. et al. Coordinated cellular neighborhoods orchestrate antitumoral immunity at the colorectal cancer invasive front. Cell 182, 1341–1359.e19 (2020).

[85] Reshef, Y. A. et al. Accurate and well-powered case–control analysis of spatial molecular data. Nat. Methods (2026). 10.1038/s41592-026-03236-1.

[86] Rifaioglu, A. S. et al. SpaCEy links spatial tissue patterns to clinical outcomes using explainable graph neural networks. Nat. Commun. 17, 10232 (2026).

[87] Rood, J. E. et al. The Human Cell Atlas from a cell census to a unified foundation model. Nature 637, 1065–1071 (2025).

[88] Bunne, C. et al. How to build the virtual cell with artificial intelligence: priorities and opportunities. Cell 187, 7045–7063 (2024).

[89] Dibaeinia, P. et al. Virtual cells need context, not just scale. Preprint at 10.64898/2026.02.04.703804 (2026).

[90] He, C. et al. Multimodal framework for the joint analysis of single-cell RNA and T cell receptor sequencing data predicts T cell response to cancer immunotherapy. Nat. Commun. 17, 3840 (2026).

[91] Pedregosa, F. et al. Scikit-learn: machine learning in Python. J. Mach. Learn. Res. 12, 2825–2830 (2011).

[92] Traag, V. A., Waltman, L. & van Eck, N. J. From Louvain to Leiden: guaranteeing well-connected communities. Sci. Rep. 9, 5233 (2019).

[93] Virtanen, P. et al. SciPy 1.0: fundamental algorithms for scientific computing in Python. Nat. Methods 17, 261–272 (2020).

[94] Virshup, I., Rybakov, S., Theis, F. J., Angerer, P. & Wolf, F. A. anndata: access and store annotated data matrices. J. Open Source Softw. 9, 4371 (2024).

[95] Slowikowski, K. slowkow/harmonypy, v0.0.10. Zenodo [DOI]: 10.5281/zenodo.12693230 (2024).

[96] Slowikowski, K., Arevalo, J. & Manning, J. slowkow/harmonypy, v0.2.0. Zenodo [DOI]: 10.5281/zenodo.18200498 (2026).

[97] Dicks, S. et al. GPU-accelerated single-cell analysis at scale with rapids-singlecell. Preprint at https://arxiv.org/abs/2603.02402 (2026).

[98] Nehar-Belaid, D. et al. Single-cell map of the healthy human immune system across the lifespan reveals unique infant immune signatures. Gene Expression Omnibus https://identifiers.org/geo:GSE233321 (2026).

[99] Gustafson, C. E. et al. Longitudinal dynamics of health and age. Human Immune System Explorer [DOI]: 10.57785/bn17-3h16 (2024).

[100] Gong, Q. et al. Deep longitudinal immune profiling reveals reprogramming of memory T cells that links to B cell dysregulation with age. Gene Expression Omnibus https://identifiers.org/geo:GSE271896 (2025).

[101] Jiang, H. & Ji, H. SampleDisco tutorial demo data: scRNA-seq and scATAC-seq COVID-19 PBMC subsets. Zenodo [DOI]: 10.5281/zenodo.22549610 (2026).

[102] Jiang, H. & Ji, H. SampleDisco, v0.10.0. GitHub https://github.com/J041120h/SampleDisco; PyPI https://pypi.org/project/sampledisco/0.10.0/(2026).

