## Supplementary Information for "SampleDisco: harmonizing single-cell data across studies and modalities to reveal sample heterogeneity"

### Contents



| | |
|---|---|
| **Supplementary Table 1: Datasets and SampleDisco settings** | **2** |
| **Supplementary Data 1: Benchmark statistics** | **4** |
| **Supplementary Figure 1: ENCODE cell spaces** | **5** |
| **Supplementary Figure 2: Runtime and memory** | **7** |
| **Supplementary Figure 3: Longitudinal RNA–protein cohort** | **9** |
| **Supplementary Figure 4: Longitudinal trait classification** | **11** |
| **Supplementary Methods 1: Data preparation** | **13** |
| **Supplementary Methods 2: Representation-block panels** | **13** |
| **Supplementary Methods 3: Benchmark methods** | **13** |
| **Supplementary Methods 4: Benchmark evaluation** | **15** |
| **Supplementary Methods 5: Longitudinal RNA–protein analysis** | **16** |
| **Supplementary References** | **19** |

### Supplementary Table 1: Datasets and SampleDisco settings

#### (A) Datasets

| Dataset | Samples | Cells | Main sample metadata | Batch structure |
| --- | --- | --- | --- | --- |
| ENCODE | $44 \times 2$ | $430{,}595 \times 2$ | Tissue (10) | Modality only |
| scBloodNL | 790 | 928,274 | Timepoint | 10x chemistry |
| Heart | $22 \times 2$ | $99{,}438 \times 2$ | Disease state (3) | Modality only |
| Lutea | $12 \times 2$ | $144{,}343 \times 2$ | Developmental age | Modality only |
| Retina | $12 \times 2$ | $134{,}905 \times 2$ | Developmental age | Modality only |
| COVID-19 scRNA-seq | 405[a] | 898,489 | Severity (4 levels) | 12 cohorts, 11 studies |
| COVID-19 scATAC-seq | 27[b] | 88,985[b] | Severity (4 levels) | One study |
| Lifespan scRNA-seq | 167 | 1,191,563 | Age (0.15–105 years) | 5 batches[c] |
| Lifespan snATAC-seq | 23 | 113,041 | Age (0.16–75.1 years) | One batch (snATAC-seq) |
| Sound Life RNA–protein | $868 \times 2$ | 8,643,765[d] | CMV serostatus, age group, sex, BMI, visit | 99 sequencing, 102 flow batches |
| Healthy aging | 316[e] | 1,915,901 | Age (25–81 years) | 14 batches |

[a] The 25-, 50-, 100- and 200-sample subsets were drawn at random within severity levels in proportion to the complete set of 405 COVID-19 scRNA-seq samples.

[b] The 27 scATAC-seq samples represent 25 specimens (blood draws) from 22 donors. Together, the 27 samples contain 88,985 nuclei. The unpaired benchmark excluded one sample containing 17 nuclei and therefore used 26 samples.

[c] The five RNA batch levels were the source study's 10x Genomics v2 and v3 chemistries, one level for each of two public studies [1, 2], and a combined level containing three healthy controls [3] and three children [4] from two further public studies. Six snATAC-seq donors probably also contributed RNA samples on the basis of exact age matches. This probable pairing was not used.

[d] The cell count comprises 4,303,765 scRNA-seq cells, with up to 5,000 cells retained per specimen, and 4,340,000 flow-cytometry events, with 5,000 events retained per specimen. The 868 specimens came from 96 donors.

[e] The released metadata contained 166 donors aged 25–81 years. One sample containing 466 cells was outside the benchmark sample set shared by all methods, leaving 316 samples for scoring.

Supplementary Table 1A: **Datasets span paired, unpaired, single-modality and longitudinal designs.** Rows list the datasets, sample and cell counts, principal sample metadata and technical batch or study structure. For paired or longitudinal multi-omics data, $a \times 2$ denotes $a$ specimens, each represented by one sample per modality. Cell counts refer to cells, nuclei or flow-cytometry events as appropriate. The COVID-19 RNA cell count is unfiltered, the lifespan RNA count precedes quality control and the healthy-aging count follows filtering. BMI, body-mass index. CMV, cytomegalovirus.

#### (B) SampleDisco settings

| Dataset | $K_1$ | $K_2$ | $K_3$ | $w_{\mathrm{RMD}}$ | $d$ | Comparison group $g(u)$ |
|---|---|---|---|---|---|---|
| ENCODE | 24 | 120 | 300 | 4.00 (0.66 in Fig. 2) | 10 | Modality |
| scBloodNL | 26 | 120 | 300 | 17.78 (Fig. 2 only) | 10 | 10x chemistry |
| Heart | 12 | 120 | 300 | 5.34 | 10 | Modality |
| Lutea | 22 | 120 | 300 | 4.14 | 10 | Modality |
| Retina | 16 | 120 | 300 | 4.72 | 10 | Modality |
| COVID-19 RNA, 25 / 50 / 100 / 200 / 405 | 12 / 14 / 19 / 16 / 20 | 120 | 300 | 5.34 / 4.99 / 4.39 / 4.72 / 4.30 | 10 | Cohort |
| COVID-19 ATAC only | 13 | 120 | 300 | 5.16 | 10 | One group |
| COVID-19 RNA–ATAC | 20 | 120 | 300 | 4.30 | 10 | Modality |
| Lifespan RNA–ATAC | 20 | 120 | 300 | 4.30 | 10 | Modality |
| Sound Life RNA–protein | 27 | 120 | 300 | 3.82 | 10 | Modality |
| Healthy aging | 9 | 120 | 300 | 6.07 | 10 | Batch |

Exceptions to the equal-weight reference-relative mean displacement (RMD) weight are marked in the table. The RMD block retains eight principal components per coarse cell type.

Supplementary Table 1B: **SampleDisco settings balance composition and displacement by default.** $K_1$, $K_2$ and $K_3$ denote the numbers of coarse cell-type clusters, medium-resolution anchors and fine-resolution anchors, respectively. $w_{\mathrm{RMD}}$ is the RMD-block weight. $d$ is the sample-embedding dimension. $g(u)$ identifies the comparison group from which each sample’s leave-one-out RMD reference is built.

### Supplementary Data 1: Benchmark statistics

Supplementary Data 1 contains the raw metric values, within-metric ranks, category scores, overall mean ranks and final rank positions of all 14 methods. Separate sheets report the paired ENCODE, heart, retina and lutea cohorts and their four-cohort mean. Further sheets cover unpaired COVID-19 RNA–ATAC and lifespan RNA–ATAC, five single-modality COVID-19 RNA sample sizes (25, 50, 100, 200 and 405 samples) and their mean, healthy-aging RNA and the combined single-modality benchmark. Raw values retain each metric’s reported scale and direction, and every benchmark sheet includes a random-reference row. The read-me sheet defines the metrics and points to the ranking procedure in Supplementary Methods 4. The “scGLUE-input comparison” sheet compares competitors run on SampleDisco’s scGLUE inputs (Supplementary Methods 3).

### Supplementary Figure 1: ENCODE cell spaces

**ENCODE cell-space visualization.** ENCODE cells were represented in the 50-dimensional composition and displacement spaces defined in the main Methods. For each space, a 15-nearest-neighbor graph was constructed using Euclidean distance over all dimensions, followed by UMAP with a minimum distance of 0.5 [5]. Both steps used rapids_singlecell v0.13.1 [6], and cells were plotted in random order.

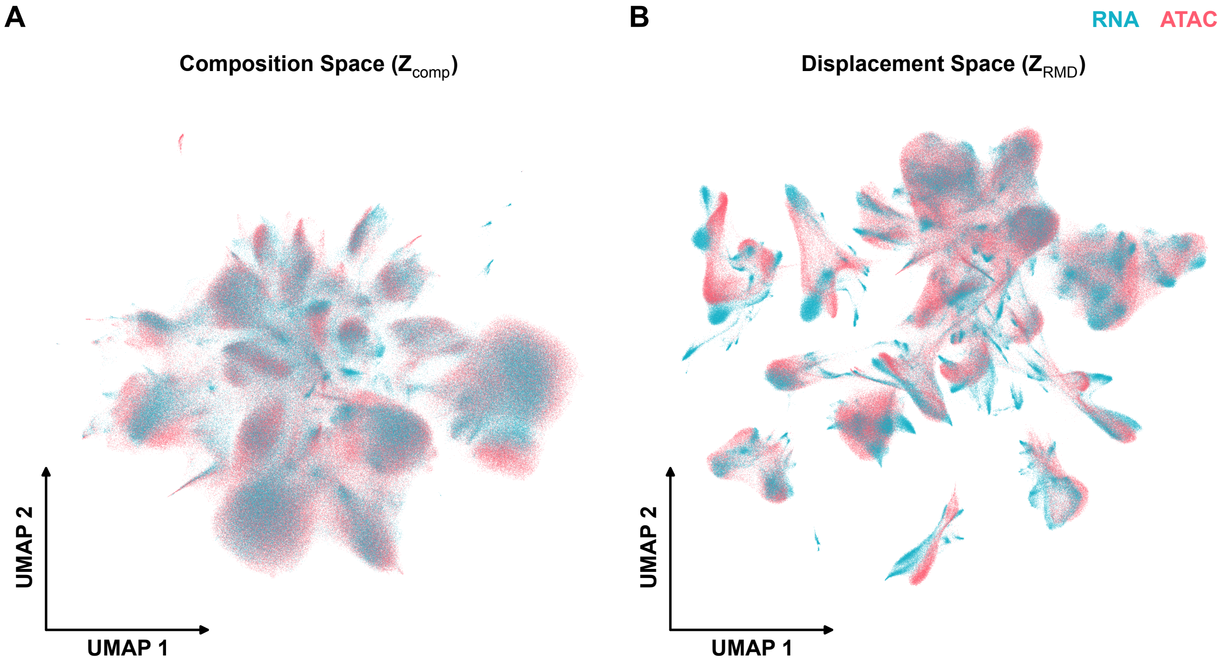


Supplementary Figure 1: **RNA and ATAC cells co-locate across structurally distinct ENCODE cell spaces.** (**A**) UMAP of the ENCODE composition cell space, $\mathbf{Z}_{\mathrm{comp}}$ (Fig. 2A). (**B**) UMAP of the ENCODE displacement cell space, $\mathbf{Z}_{\mathrm{RMD}}$. Both panels use the same UMAP settings described above. Cells are colored by modality, with RNA in teal and ATAC in pink-red. The cohort comprises 835,934 integrated cells (415,746 RNA and 420,188 ATAC) from 88 samples (44 RNA and 44 ATAC), 44 specimens and 10 tissues.

### Supplementary Figure 2: Runtime and memory

**Runtime and memory profiling.** All methods were run on the same high-performance computing cluster. All methods were timed on a dedicated GPU node with eight CPU cores, one NVIDIA L40S GPU and 500 GB of system memory. Wall-clock time covered the complete process from the cell object to the sample embedding, and peak memory was peak resident-set memory.

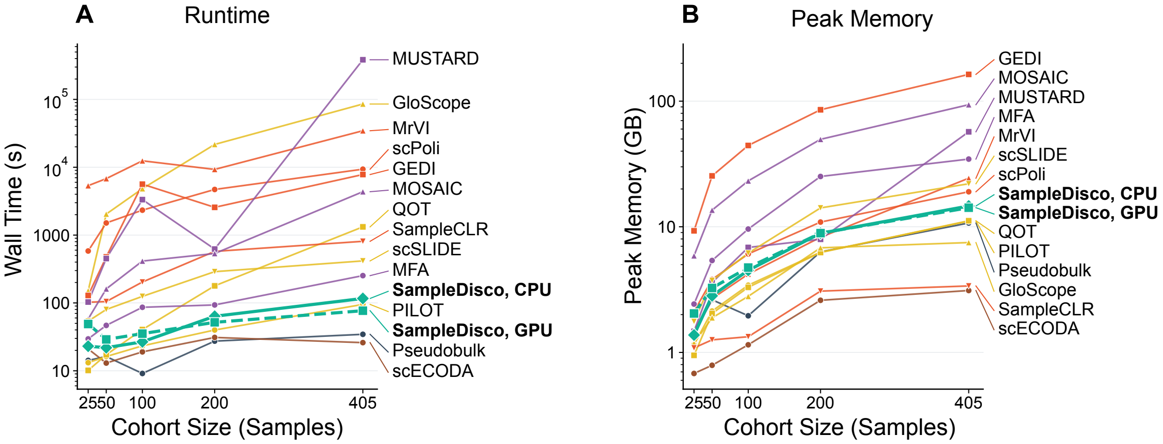


Supplementary Figure 2: **Runtime and peak memory usage across COVID-19 RNA cohort sizes.** (**A**) Wall-clock time in seconds and (**B**) peak resident-set memory in gigabytes at sample sizes of 25, 50, 100, 200 and 405. Both vertical axes use logarithmic scales. SampleDisco CPU is the solid teal line with diamonds, and SampleDisco GPU is the dashed teal line with squares. The 13 competing methods are labeled at the right of each line. Pseudobulk denotes naive pseudobulk. Hardware and measurement procedures are described above.

### Supplementary Figure 3: Longitudinal RNA–protein cohort

**Longitudinal identity and sex comparisons.** Using the Fig. 5 embedding, Supplementary Fig. 3 applied the identity check to the two exchanged specimens and compared sex within and across assays, including representation-block shares and per-component differences. Procedures are described in Supplementary Methods 5.

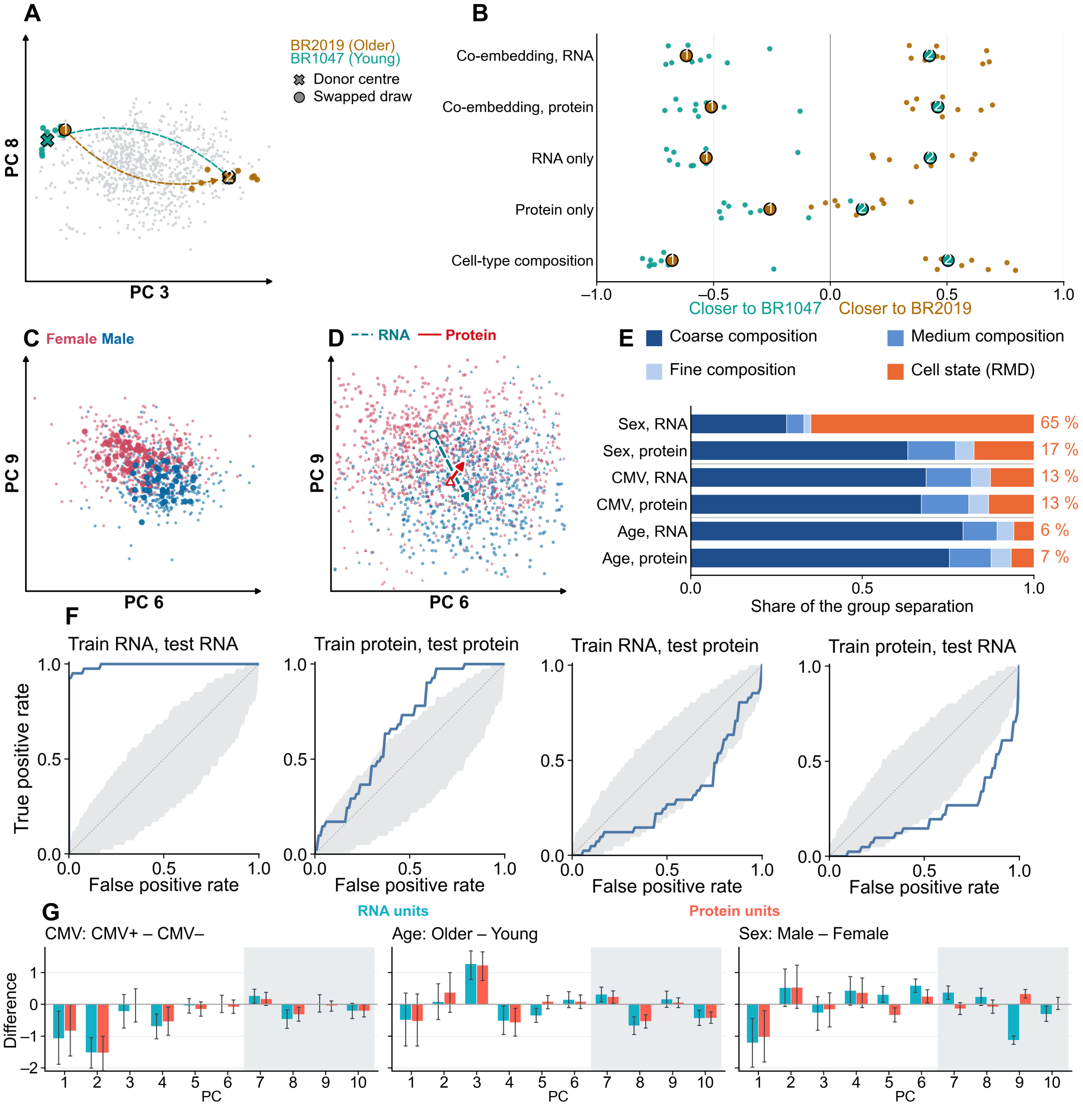



Supplementary Figure 3: **Donor identity is shared across RNA and protein views, whereas sex structure is assay specific.** The cohort comprised 868 blood draws (specimens) from 96 donors, with RNA and protein samples. (**A**) Co-embedding RNA PC3 and PC8 for KT02313 (1, labeled BR2019) and KT02314 (2, labeled BR1047). Gold and teal identify donors, crosses their centers, numbered circles the exchanged draws and arrows their labeled centers. Centers exclude both draws. (**B**) Relative donor-center score, $(d_{\mathrm{BR1047}} - d_{\mathrm{BR2019}})/(d_{\mathrm{BR1047}} + d_{\mathrm{BR2019}})$, in five representations. (**C**, **D**) PC6 and PC9 by sex for 55 female and 41 male donors. Small and large points denote draws and donor means. D uses RNA circles and protein triangles. Sixty-nine samples (25 RNA and 44 protein) are outside C's range. (**E**) Trait-separation shares from three composition blocks and RMD, printed in orange. (**F**) Sex-classification ROC curves for four assay pairs. Gray bands are 2.5th–97.5th percentiles of 1,000 donor-label permutations. Dotted diagonals mark chance. (**G**) Per-component donor-mean differences for CMV, age and sex. Light blue and salmon denote RNA and protein. Error bars are donor-bootstrap 95% confidence intervals.

### Supplementary Figure 4: Longitudinal trait classification

Age-group and CMV-serostatus classification, cross-validation, per-draw scoring and donor-bootstrap procedures followed Supplementary Methods 5.

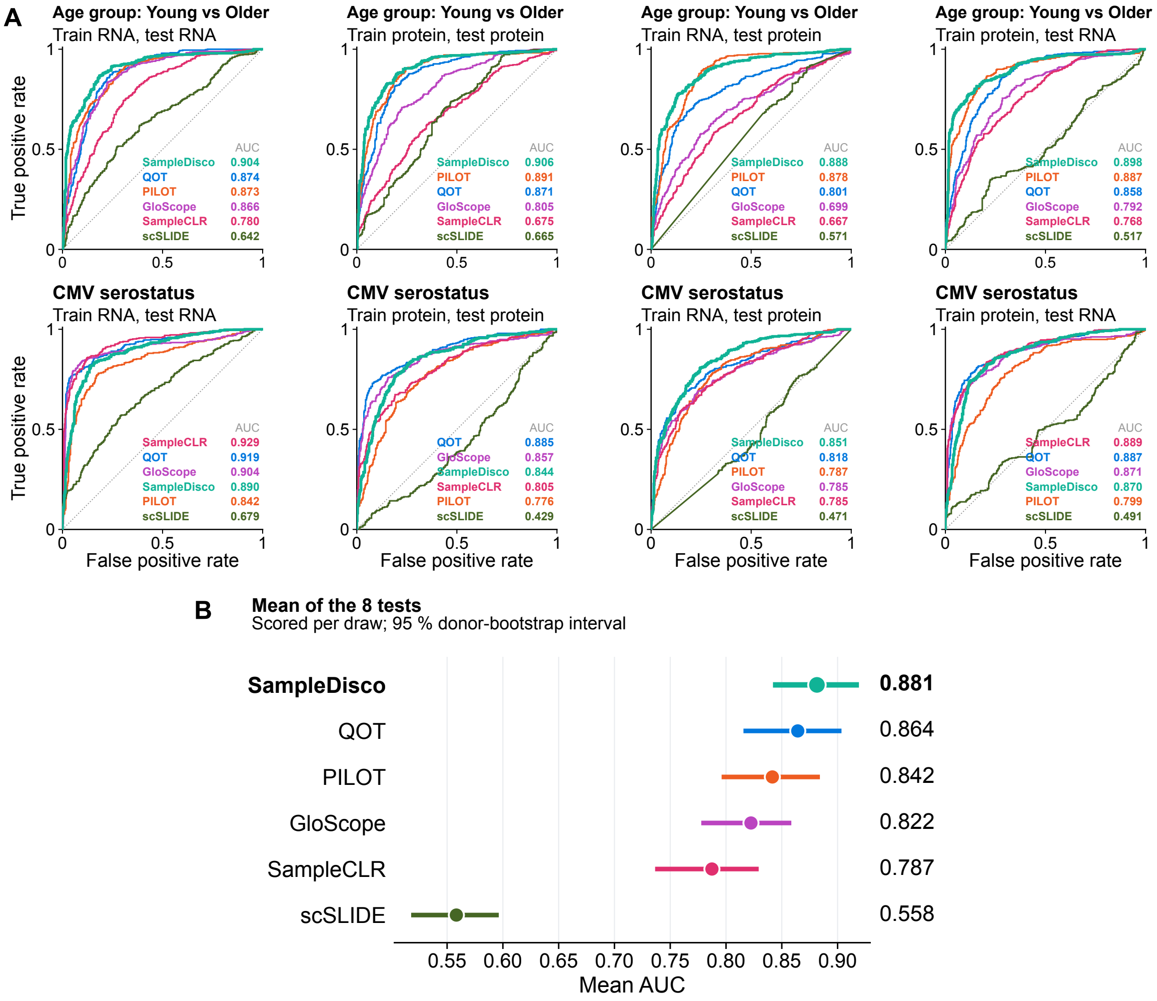


Supplementary Figure 4: **SampleDisco achieves the highest mean per-draw AUC across longitudinal trait-classification tests.** (**A**) Receiver operating characteristic curves scored per draw for age group (Young versus Older, top row) and CMV serostatus (bottom row) across four train–test assay pairs. The analysis included 868 blood draws (specimens) from 96 donors: 450 Older and 418 Young draws from 47 and 49 donors, respectively, and 392 CMV-positive and 476 CMV-negative draws from 44 and 52 donors. Curves denote SampleDisco (teal-green, thicker line), QOT (blue), PILOT (orange), GloScope (purple), SampleCLR (magenta) and scSLIDE (dark olive). Legends are ordered by AUC within each panel, and dotted diagonals mark chance. (**B**) Mean per-draw AUC across the eight tests in A. Points denote method means, bars span the 2.5th–97.5th percentiles of 1,000 donor-bootstrap resamples without refitting and values are printed at right.

### Supplementary Methods 1: Data preparation

Analyses used the standard preprocessing described in the main Methods. Default RNA filters retained genes detected in at least 500 cells and cells with at least 500 detected genes and less than 20% mitochondrial counts. RNA preprocessing selected 2,000 highly variable genes and used 20 PCA components and 30 Harmony iterations. Default ATAC filters retained cells with 2,000–15,000 detected features and included doublet detection, followed by 50 LSI components. Multi-omics preprocessing selected 2,000 genes and 50,000 peaks and supplied 50 PCA and 50 LSI components to scGLUE. The default Leiden resolution was 0.8. Dataset descriptions are provided in Supplementary Table 1, and accessions are in the main-text Data availability statement.

**RNA–ATAC cell embeddings.** For multi-omics analyses, 50 RNA PCA and 50 ATAC LSI components were supplied to scGLUE [7]. For the unpaired COVID-19 and lifespan cohorts, technical batch was removed for the RMD space and sample identity was removed for the composition space. RNA Leiden labels were transferred to ATAC cells by nearest-neighbor assignment.

**Gene-activity input for benchmark methods.** All competing methods received ATAC data as Signac v1.16.0 gene activity [8], computed from fragment files with EnsDb.Hsapiens.v86 hg38 annotations, all gene biotypes and Signac's default gene-body-plus-2-kb-upstream window.

**Longitudinal RNA–protein cohort.** Processed Sound Life objects [9] were obtained from the Human Immune System Explorer [10]. Analysis details are in Supplementary Methods 5.

### Supplementary Methods 2: Representation-block panels

Both Fig. 2 weights were selected with the four-term objective in the main Methods. The timepoint and pathogen comparison used only stimulated scBloodNL samples because untreated samples occurred only at baseline.

### Supplementary Methods 3: Benchmark methods

Methods were run from their released implementations with only input locations and documented parameters configured, except for the deviations listed below. The paired cohorts and COVID-19 RNA used objects from SampleDisco's default preprocessing. For each unpaired cohort, COVID-19 and lifespan, the competing methods read one shared object constructed by normalization and $\log(1 + x)$ transformation within each modality, selection of 2,000 highly variable genes, feature-wise standardization within modality and PCA to 50 components. Methods requiring cell-type labels received Leiden labels obtained from a Harmony-corrected copy of this object, and R implementations received equivalent Seurat objects converted with sceasy. The COVID-19 subsamples described in Supplementary Table 1A retained at least two samples in every represented severity level.

Outputs were reduced to ten dimensions where possible. Outputs of methods that generate sample–sample distances were converted to ten-dimensional coordinates by classical multidimensional scaling (MDS), except that QOT and PILOT used metric MDS implemented by SMACOF in scikit-learn with random seed 42 for unpaired COVID-19. A batch factor was supplied to the methods that support batch handling (GEDI, scPoli, MrVI and SampleCLR), and the remaining competitors received none.

- **SampleDisco** used the settings in Supplementary Table 1B.

- **Naive pseudobulk** averaged log-normalized highly variable genes within each sample and applied PCA to ten components.

- **scECODA** v1.1.6 used coarse cell-type counts, centered log-ratio transformation and PCA [11]. Matrix rank limited five datasets to 3–8 dimensions.

- **PILOT** v2.0.6 computed cell-type-specific Wasserstein distances in PCA space [12].

- **QOT** used the public implementation with common PCA coordinates and coarse labels [13].

- **GloScope** v1.4.0 used $k = 25$ nearest-neighbor densities [14].

- **scSLIDE** used the Seurat v6.0.0 custom-embedding workflow on the common cell-level PCA coordinates, without phenotype labels [15]. It sketched 5,000 landmark cells by leverage score, linked each cell to its five nearest landmarks, formed landmark-by-sample counts with chi-squared normalization and computed a ten-component diffusion map. Components with negative eigenvalues were returned as zeros, leaving 3–9 nonzero dimensions in six datasets.

- **scPoli** used scArches v0.6.1 on raw counts with sample and technical batch as separate condition keys [16].

- **GEDI** v1.0.2 used $K = 10$ factors, centered learned parameters within batch and applied SVD to the 20 most variable parameters [17].

- **MrVI** used scvi-tools v1.4.2 on raw counts with technical batch as a nuisance covariate, averaged cell-type-specific distances and applied MDS [18].

- **SampleCLR** v0.0.1 used common cell-level PCA coordinates and its batch-aware variant [19]. The runner unwrapped the feature-and-weight tuple returned by the default diversity regularizer before both discriminator paths. Its 64-dimensional output was reduced to ten dimensions by PCA.

- **MFA** used liana v1.6.1 on raw counts and coarse labels, with cell-type pseudobulks as views [20].

- **MUSTARD** v1.0 used TSCAN v1.44.0 pseudotime and binned normalized expression within samples [21, 22].

- **MOSAIC** v1.0.0 used one concatenated log-normalized gene-level feature space without a batch argument [23].

**scGLUE-input comparison.** PILOT, QOT, GloScope, SampleCLR and scSLIDE were rerun with SampleDisco’s scGLUE cell embedding and, where required, its coarse cell-type labels. scSLIDE retained its benchmark expression object and used its cells with scGLUE coordinates. Paired PILOT and QOT used SampleDisco’s coarse Leiden clusters (Supplementary Table 1B), whereas their unpaired COVID-19 and lifespan runs used labels stored in the SampleDisco objects, comprising 17 and 19 clusters, respectively. All other methods retained their benchmark rows, and rankings were computed as in Supplementary Methods 4. Other settings matched the main benchmark. Results are in the “scGLUE-input comparison” sheet of Supplementary Data 1.

### Supplementary Methods 4: Benchmark evaluation

**Common scoring procedure.** Each method was scored on the samples present in its embedding, with RNA and ATAC samples scored separately in multi-omics cohorts. All output dimensions were scored with Euclidean distances after global root-mean-square rescaling. Neighborhood metrics used $k = \min(15, \lfloor n/3 \rfloor)$. Batch metrics used RNA samples only for unpaired COVID-19 and lifespan, whereas modality metrics used all samples.

**Batch- and modality-removal metrics.** The $k$-nearest-neighbor (kNN) mixing score was the proportion of a sample's neighbors belonging to another batch or modality divided by the proportion expected by chance, capped at 1, averaged within levels and then across levels, with higher values indicating better mixing. Batch $R^2 \mid$ label was the multivariate trace partial $R^2$ contributed by batch indicators after fitting the biological label, with lower values indicating less residual batch structure. Modality $R^2 \mid$ label was defined identically with modality replacing batch, with lower values indicating better modality removal.

**Biology-preservation metrics.** Label $R^2 \mid$ batch was the multivariate trace partial $R^2$ contributed by the biological label after fitting batch, with categorical and ordinal labels represented by indicator variables and age represented by one linear term, and higher values indicating stronger biological variation preservation. Label distance was a stratified Mantel statistic in which, within each batch level containing at least three samples, Spearman correlation was calculated between pairwise embedding distance and either the absolute label difference for numeric or ordinal labels or an indicator that the two labels differed for categorical labels, then averaged across strata with weights proportional to the number of eligible pairs. Paired cohorts used modality as the stratum, and higher label-distance scores indicated better preservation.

**Pairing metrics.** For paired cohorts, partner rank was the normalized rank of the matched cross-modal sample among all other samples, computed as the zero-based rank of the specimen's sample from the other modality divided by $n - 2$ and averaged over RNA-to-ATAC and ATAC-to-RNA searches, with lower values indicating better pairing. Relative partner distance was the mean Euclidean distance between the RNA and ATAC samples of each specimen divided by the mean distance over all RNA–ATAC combinations, with 1 corresponding to random pairing and lower values indicating better pairing.

**Ranking.** For each metric and dataset, a method's rank equaled one plus the number of the 14 methods that performed better by more than $\max(0.01 \times \text{metric range}, 10^{-6})$, where the range was calculated across the 14 methods and excluded Random. Final positions equaled one plus the number of methods with a lower overall score, using a tolerance of $10^{-9}$. Per-dataset ranks were averaged over the four paired cohorts or the five COVID-19 RNA sample sizes. Each category score was the mean rank of its two metrics, the overall score was the mean of the category scores, and the single-modality panel averaged the COVID-19 RNA and healthy-aging overall scores. A ten-dimensional Gaussian embedding generated with seed 0 was scored as a Random reference but was never included in the rankings.

**Benchmark-specific scoring.** Paired cohorts used modality as batch and their tissue, disease-state or developmental-age labels. Unpaired COVID-19 used cohort plus an ATAC level as batch and ordinal severity as label. Lifespan used study or assay batch and $\log_{10}$ age. COVID-19 RNA used cohort and ordinal severity, and healthy aging used processing batch and age. MUSTARD returned 197 samples in the 200-sample COVID-19 analysis and was scored on those samples.

**Association tests in Fig. 4.** For Fig. 4C, H and I, the reported $r$ was the multiple correlation from regressing the label on the plotted pair of components. Fig. 4C fitted this statistic separately in RNA and ATAC samples, whereas Fig. 4F used the absolute Pearson correlation between PC1 and $\log_{10}$ age. The Fig. 4I component pair maximized the multiple correlation over all 45 pairs, and its selection-adjusted $P$ value repeated this search in every permutation and compared the observed statistic with the permutation maxima. Each test used 1,000 permutations with seed 0. Labels were permuted as whole-donor blocks. When labels varied within donors, label vectors were exchanged between donors with the same number of samples.

#### Supplementary Methods 5: Longitudinal RNA–protein analysis

**Cohort and assays.** Sound Life donors were stratified by age group, CMV serostatus and sex, with BMI available for a subset [9, 24]. Repeated blood draws (specimens) covered two vaccination series, a matched no-vaccine series and stand-alone visits. CMV was treated as one enrollment value per donor.

**Cell processing and cross-assay co-embedding.** RNA cells and gated flow events were subsampled within draws and co-embedded with MaxFuse v0.0.2 [25]. The analysis used linked gene–protein features, RNA highly variable genes, a matching ratio of 3, metacell size 2, 15 neighbors, SVD dimensions 25 and 20, and 20 canonical-correlation components. Forty fitted shards were combined by one pooled canonical-correlation fit. Harmony correction used the covariates described in the main Methods.

**Sample embedding.** Sample-level Harmony used modality crossed with technical batch, giving 201 levels from 99 sequencing and 102 flow batches. The 27 coarse cell types were the source-study annotations. Other settings are in Supplementary Table 1B.

**Association testing and trait planes.** Embedding-wide $R^2$ was the mean of the per-component $R^2$ values from the main Methods, weighted by each component's share of total embedding variance. Donor and draw-level factors were tested on draw means of the RNA and protein samples, whereas modality was tested on all 1,736 samples. The dashed line in Fig. 5I marks the mean of the permutation null. Donor traits were permuted among donors, draw factors within donors and modality within draws. Embedding-wide significant traits were displayed using the two significant components with the largest donor-level $R^2$.

**Cross-assay directions and donor retrieval.** Trait-direction agreement was the cosine between assay-specific donor-mean class differences and used matched donor-label permutations. Retrieval succeeded when at least one of the five nearest samples from the other assay came from the same donor. Any draw from that donor, including the query's own draw, counted as a hit. Donor-specific chance was computed by the hypergeometric distribution from the donor's number of draws. $P$ values used 1,000 permutations of donor labels among the neighbors with seed 0.

**Phenotype prediction.** The multilayer perceptron (main Methods) was trained with Adam for 200 epochs at learning rate 0.001 in 200-sample mini-batches. Outer five-fold validation was stratified by trait and grouped by donor with seed 0. Models were trained on one assay and tested within or across assays. Donor-level AUC used probabilities averaged across draws. The null refitted the model for each of 1,000 donor-label permutations. For Supplementary Fig. 4, per-draw AUC was calculated over the 868 out-of-fold predictions, using the sample from the test assay for cross-assay predictions. The summary was the mean of the eight AUCs, with 95% intervals from 1,000 donor-bootstrap resamples with seed 0 that retained all draws from each resampled donor without refitting. Within-batch AUC used pairwise concordance between trait-discordant draws from the same sequencing batch, using the concatenated RNA and protein coordinates of each draw as 20 features. Ties counted one-half, and $P$ values used the same donor-label permutations.

**Method comparison.** PILOT, QOT, GloScope, SampleCLR and scSLIDE were run on all cells and events listed in Supplementary Table 1A, using the 20-dimensional MaxFuse cell embedding before Harmony correction and the 27 source-study cell types where labels were required. SampleCLR received modality crossed with technical batch as its 201-level batch factor. PILOT, QOT, GloScope and scSLIDE received no batch factor. scSLIDE computed leverage scores for landmark sampling on the MaxFuse coordinates because the assays shared no gene features. Other settings and output reductions followed Supplementary Methods 3. SampleDisco used the Fig. 5 embedding. All methods used the same classifier, folds and per-draw scoring described above.

**Covariate-removal rounds.** The covariate-removal rounds retained the first round's composition embedding. CMV, age group and sex were added sequentially to both the displacement embedding's cell-level Harmony key and the sample-level Harmony key. BMI was not removed.

**Movement over time.** Assay-specific age directions were leave-one-donor-out differences between age-group means. The vaccination direction contrasted Year-1 Day-0-to-Day-7 movement with the matched no-vaccine step in draw means and was estimated with the scored donor left out. Tests used 1,000 two-sided whole-donor sign flips and reported the resulting $P$ values. For the defining Year-1 contrast, each sign flip repeated the leave-one-donor-out direction estimation. Effect size was the mean donor-level contrast divided by its sample standard deviation.

**Sample-fate model.** A donor-centered linear model predicted later embedding positions from elapsed years, seasonal sine and cosine terms and indicators for Day-7 and Day-90 visits in the Year-1, Year-2 and no-vaccine series under ten-fold donor-grouped validation with seed 0. Baselines used each held-out donor's first three draws after removal of these model terms. Later-draw deviations were ranked by the maximum deviation along the CMV axis. This axis was the leave-one-donor-out difference between CMV-positive and CMV-negative donor means over the ten components of draw means, scaled so that 0 and 1 were the corresponding class means. The expected-path band was $\pm 1.96$ standard deviations of other donors' later-draw residuals along this axis. For Fig. 5M, the horizontal coordinate was the CMV log-odds score of the multilayer perceptron fitted to standardized concatenated RNA and protein coordinates of all draws except the displayed donor's, with 0 as the decision boundary. The vertical coordinate was days since the donor's first draw. Expected positions were obtained by applying the fate model separately to each assay and scored with the same classifier.

**Exchanged-draw check.** Draws were screened by comparing each draw's distance to its own donor center and to every other donor center, with centers calculated after excluding that draw. Supplementary Fig. 3A–B used the two components with the largest standardized difference between the displayed donors' centers. The representations were the co-embedding RNA and protein samples, the RNA-only and protein-only embeddings, and the first ten PCs of square-root-transformed source-study cell-type fractions. Recorded labels were retained.

**Representation-block shares.** For RNA and protein separately, the donor-mean class difference in the weighted concatenated block features was projected onto the unit class-difference direction in the pre-correction PCA, mapped back through the PCA loadings. Feature-level projections were summed within the coarse, medium, fine and RMD blocks to give additive block shares.

### Supplementary References


[1] Wang, Y. *et al.* Integrating single-cell RNA and T cell/B cell receptor sequencing with mass cytometry reveals dynamic trajectories of human peripheral immune cells from birth to old age. *Nat. Immunol.* **26**, 308–322 (2025).

[2] Deng, Y. *et al.* Single-cell analysis of human thymus and peripheral blood unveils the dynamics of T cell development and aging. *Nat. Aging* **5**, 2494–2513 (2025).

[3] Wang, Z. *et al.* Single-cell RNA sequencing of peripheral blood mononuclear cells from acute Kawasaki disease patients. *Nat. Commun.* **12**, 5444 (2021).

[4] Zhong, J. *et al.* Single-cell RNA sequencing reveals the molecular features of peripheral blood immune cells in children, adults and centenarians. *Front. Immunol.* **13**, 1081889 (2023).

[5] McInnes, L., Healy, J. & Melville, J. UMAP: uniform manifold approximation and projection for dimension reduction. Preprint at https://arxiv.org/abs/1802.03426 (2018).

[6] Dicks, S. *et al.* GPU-accelerated single-cell analysis at scale with rapids-singlecell. Preprint at https://arxiv.org/abs/2603.02402 (2026).

[7] Cao, Z.-J. & Gao, G. Multi-omics single-cell data integration and regulatory inference with graph-linked embedding. *Nat. Biotechnol.* **40**, 1458–1466 (2022).

[8] Stuart, T., Srivastava, A., Madad, S., Lareau, C. A. & Satija, R. Single-cell chromatin state analysis with Signac. *Nat. Methods* **18**, 1333–1341 (2021).

[9] Gong, Q. *et al.* Multi-omic profiling reveals age-related immune dynamics in healthy adults. *Nature* **648**, 696–706 (2025).

[10] Gustafson, C. E. *et al.* Longitudinal dynamics of health and age. Human Immune System Explorer https://doi.org/10.57785/bn17-3h16 (2024).

[11] Halter, C., Andreatta, M. & Carmona, S. J. Cell type composition drives patient stratification in single-cell RNA-seq cohorts. Preprint at https://doi.org/10.64898/2026.03.27.714811 (2026).

[12] Joodaki, M. *et al.* Detection of patient-level distances from single cell genomics and pathomics data with optimal transport (PILOT). *Mol. Syst. Biol.* **20**, 57–74 (2024).

[13] Wang, Z. *et al.* QOT: quantized optimal transport for sample-level distance matrix in single-cell omics. *Brief. Bioinform.* **26**, bbae713 (2025).

[14] Wang, H., Torous, W., Gong, B. & Purdom, E. Visualizing scRNA-Seq data at population scale with GloScope. *Genome Biol.* **25**, 259 (2024).

[15] Jiang, L. *et al.* Reconstructing developmental and disease progression with sample-level embeddings. *Cell* (2026).

[16] De Donno, C. *et al.* Population-level integration of single-cell datasets enables multi-scale analysis across samples. *Nat. Methods* **20**, 1683–1692 (2023).

[17] Madrigal, A., Lu, T., Soto, L. M. & Najafabadi, H. S. A unified model for interpretable latent embedding of multi-sample, multi-condition single-cell data. *Nat. Commun.* **15**, 6573 (2024).

[18] Boyeau, P. *et al.* Deep generative modeling of sample-level heterogeneity in single-cell genomics. *Nat. Methods* **22**, 2264–2274 (2025).

[19] Shitov, V. *et al.* Great patients embed alike: contrastive learning for sample representation from single-cell data. Preprint at https://openreview.net/forum?id=0eenZ5FvH1 (2025).

[20] Ramirez Flores, R. O., Lanzer, J. D., Dimitrov, D., Velten, B. & Saez-Rodriguez, J. Multicellular factor analysis of single-cell data for a tissue-centric understanding of disease. *eLife* **12**, e93161 (2023).

[21] Zhuang, H. *et al.* Trajectory-guided dimensionality reduction for multi-sample single-cell RNA-seq data reveals biologically relevant sample-level heterogeneity. *Bioinformatics* **42**, btag192 (2026).

[22] Ji, Z. & Ji, H. TSCAN: Pseudo-time reconstruction and evaluation in single-cell RNA-seq analysis. *Nucleic Acids Res.* **44**, e117–e117 (2016).

[23] Lu, C., Kluger, Y. & Ma, R. MOSAIC: a spectral framework for integrative phenotypic characterization using population-level single-cell multi-omics. Preprint at https://doi.org/10.64898/2026.02.10.705077 (2026).

[24] Smithmyer, M. E. *et al.* Longitudinally stable T cell function and innate immune activation distinguish healthy adult immunotypes. *Sci. Transl. Med.* **17**, eadt4605 (2025).

[25] Chen, S. *et al.* Integration of spatial and single-cell data across modalities with weakly linked features. *Nat. Biotechnol.* **42**, 1096–1106 (2024).
